# Oxidative substrate conditioning promotes metabolic flexibility and mitochondrial resilience in human stem cell-derived RPE

**DOI:** 10.64898/2026.12.20.775590

**Authors:** Mayuri Bhargava, Asfa Alli-Shaik, Yeo Yan Zhuang, Vinod Selvan, Karishma Mehta, Regha Kakkad, Xinyi Su

## Abstract

Native retinal pigment epithelium (RPE) relies predominantly on oxidative metabolism supported by photoreceptor-derived lactate, yet stem cell-derived RPE is conventionally cultured in glucose-rich media. This metabolic mismatch may obscure native bioenergetic programs and cellular responses to disease-relevant stress, compromising disease modeling and regenerative applications. Here, we demonstrate that four weeks of lactate or pyruvate conditioning establishes an oxidative metabolic state while preserving RPE identity and specialized functions. Oxidatively conditioned cells exhibit greater mitochondrial respiratory capacity, reduced oxidative stress and pronounced dependence on mitochondrial pyruvate transport. Following oxidized low-density lipoprotein (oxLDL) challenge, these cells preserve mitochondrial respiration, mitophagy and viability while retaining inducible glycolytic capacity. Transcriptomic analyses reveal greater baseline representation of oxidative and anaplerotic pathways, alongside greater similarity to native human RPE. Our findings establish substrate availability as a determinant of metabolic flexibility and stress resilience, highlighting its importance for developing authentic disease models and metabolically robust cell therapies.

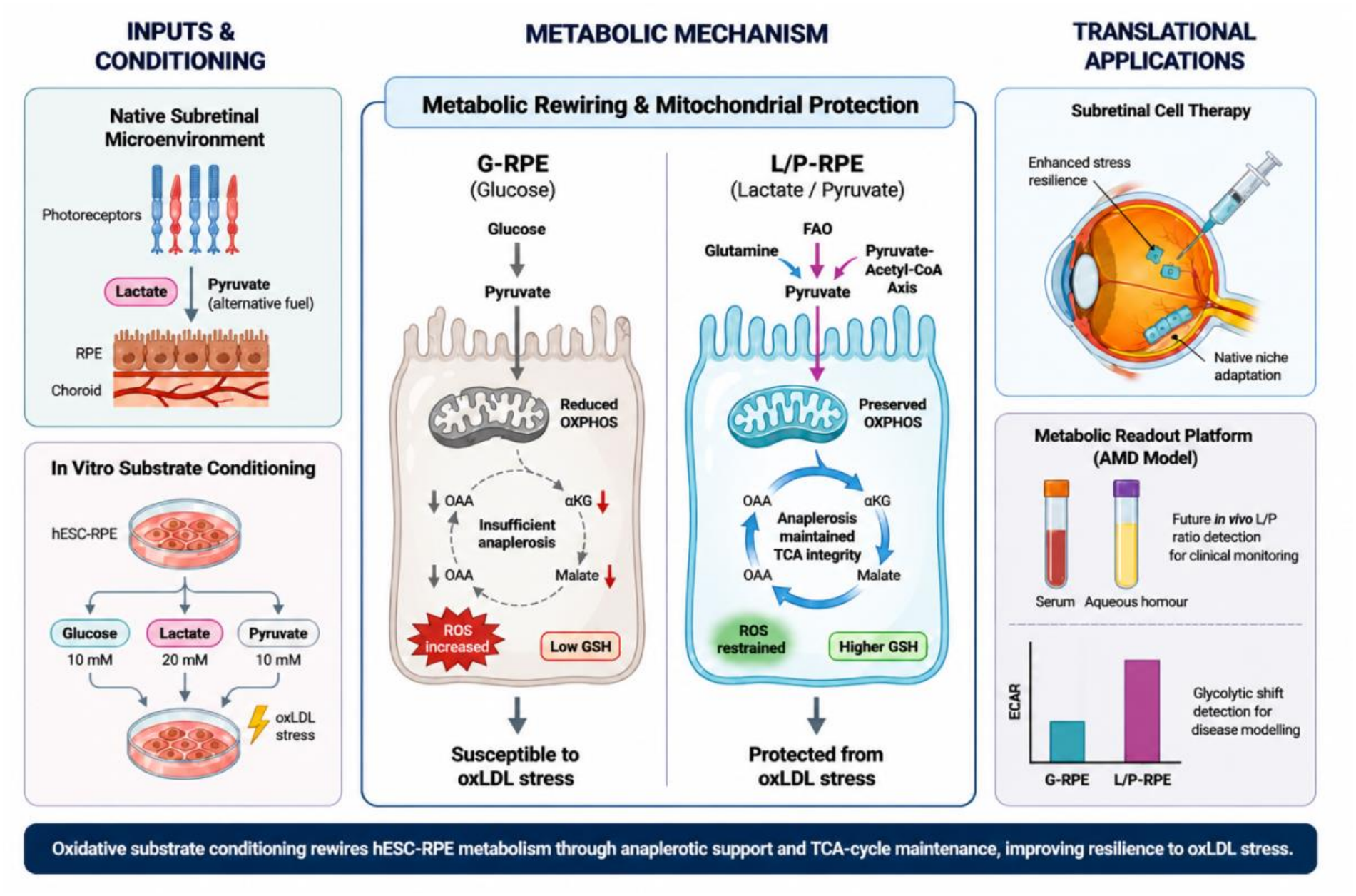

Created in https://BioRender.com

## Introduction

The retinal pigment epithelium (RPE) is a highly specialised, post-mitotic epithelium that performs metabolically demanding functions essential for photoreceptor (PR) survival, including phagocytosis of shed outer segments, retinoid recycling, lipid processing, metabolite transport, and maintenance of redox homeostasis^1–3^. Being strategically located between choroid and neural retina, this polarised layer of cells operates within one of the most metabolically active environments in the body^4,5^. This places excessive oxidative strain on RPE^6–8^. Hence, preservation of its mitochondrial function is extremely crucial for maintaining retinal homeostasis^9–12^.

Accumulating evidence from literature has identified RPE metabolic dysfunction as a key event in the pathogenesis of age-related macular degeneration (AMD), preceding overt cell loss and structural degeneration^13–16^. Human cadaver studies and animal models have described mitochondrial abnormalities, impaired oxidative phosphorylation (Oxphos), increased oxidative stress, altered mitochondrial quality control, and disruption of energy metabolism in diseased RPE^13,16,17^. Metabolic resilience of RPE is therefore critical to lifelong retinal health^18^, especially when RPE and photoreceptors share a unique symbiotic relationship^6,19^.

*In vivo*, there exists fundamental differences in RPE metabolism and that from neural retina. Photoreceptors (PRs) utilise aerobic glycolysis producing lactate as a by-product, which is continuously released into the subretinal space^6,19^. The RPE, in contrast, is highly oxidative and utilises lactate released by the PRs, while fatty acids derived from PR outer segment turnover and the choroidal circulation provide an additional source of mitochondrial fuel^6,20^. This metabolic coupling creates an ecosystem to ensure efficient nutrient utilisation, preserve retinal homeostasis, and maintain visual function. RPE preferentially transports glucose to PRs, whilst PR-derived lactate suppresses glycolysis in RPE. This arrangement preserves glucose availability for the neural retina while simultaneously supporting energetic requirements for the highly metabolic RPE^14,21^. Consistent with this concept, high lactate concentrations have been measured in the subretinal space in mice models, and RPE cells have shown to express specialised monocarboxylate transporters that facilitate lactate transport across the epithelium. Furthermore, conditional reduction of glucose transport into RPE has been reported to preserve RPE differentiation and polarity, suggesting that glucose uptake by the RPE may be less critical for cellular identity than traditionally assumed^19,21–23^. Native RPE also has been shown to utilise proline, fatty acids, glutamine, and ketone bodies to meet its phenomenal energetic demands while conserving choroidal glucose for the neural retina^24–26^. Even isolated native rodent RPE retains this distinct metabolic specialization, maintaining a distinct capability to utilize alternative monocarboxylates and amino acids to support differentiation and outer retinal homeostasis^27^. This data is corroborated by studies in isolated mice RPE which exhibits comparatively low glycolytic gene expression^28,29^. These findings support a model in which glucose utilisation in RPE serves predominantly anabolic and redox-regulatory functions such as pentose phosphate pathway flux, serine/glycine biosynthesis, and glycogen buffering rather than high-flux glycolytic ATP production^28,30^. However, despite increasing evidence that native RPE preferentially relies on oxidative metabolism, the extent of RPE-intrinsic glycolytic activity remains incompletely resolved. Interpretation has been complicated by transcriptomic and metabolomic datasets generated from mixed RPE/choroid preparations, in which vascular and stromal populations contribute substantially to measured glycolytic signatures^19,22,28,31^. Consequently, it remains difficult to distinguish the intrinsic metabolic requirements of the RPE from those of neighbouring tissues, particularly in human studies.

Recognition that substrate availability shapes cellular metabolism has prompted increasing use of alternative carbon sources to investigate mitochondrial function and metabolic flexibility^32,33^. Galactose-based culture systems have been widely employed in neurons and other metabolically active cells to suppress glycolytic ATP generation, increase mitochondrial dependence, reveal latent bioenergetic phenotypes, and improve detection of mitochondrial defects^34,35^. Similar approaches have subsequently been applied to RPE models to investigate mitochondrial quality control and bioenergetic regulation, demonstrating that substrate availability profoundly influences cellular metabolic state and its resistance to oxidative stress^27,36–40^. Nevertheless, these studies are largely based on short-term utilisation of oxidative substrates such as galactose, lactate and fatty acids either as tools to attenuate metabolic stress or to interrogate specific metabolic mechanisms, rather than as long-term strategies to promote native-like oxidative metabolism.

Despite growing recognition that native RPE exists within an oxidative, lactate-rich metabolic environment^28^, most contemporary *in vitro* RPE models continue to rely on glucose-rich culture media that poorly reflect substrate availability in the outer retina. High glucose availability promotes glycolytic flux and suppresses oxidative metabolism through the Crabtree effect^34,35^, even in the presence of functional mitochondria. Consequently, cultured RPE frequently adopt a glucose-dependent metabolic state characterised by elevated baseline glycolysis and reduced reliance on oxidative phosphorylation^29,33^. Such conditions may obscure intrinsic oxidative metabolic programmes and impose a bioenergetic phenotype that differs substantially from that of healthy native RPE. This limitation is particularly important because current RPE *in vitro* models are increasingly used to investigate metabolic dysfunction in AMD. Standard glucose-rich culture conditions may also compromise the ability to detect authentic metabolic adaptation during stress. Additionally, bioenergetic vulnerability of RPE to oxidative stress underscores the need for therapeutic strategies that enhance mitochondrial resilience and metabolic robustness in transplantable RPE cells.

Consequently, a major knowledge gap remains. Although non-glucose substrates have been extensively investigated in other cell systems and transiently explored in RPE, no study has comprehensively examined whether mature human stem cell-derived RPE can be maintained long term in the complete absence of glucose whilst preserving epithelial identity, polarity, barrier function, mitochondrial homeostasis, and specialised RPE functions. Furthermore, it remains unknown whether chronic exposure to glucose itself suppresses latent oxidative metabolic programmes and impairs adaptive bioenergetic responses to pathological stress.

In our study, we have established long-term glucose-free human embryonic stem cell–derived RPE (hESC-RPE) cultures maintained for 4 weeks in lactate– or pyruvate-based media, thereby advancing beyond the transient substrate substitution paradigms reported previously. To determine how substrate availability influences RPE metabolism and stress responses, we cultured mature human stem cell-derived RPE under conventional glucose-containing conditions or in glucose-free media supplemented with lactate or pyruvate to promote a native-like oxidative metabolic state. This experimental design uncoupled mitochondrial respiration from glucose-dependent cytosolic metabolism^41^, enabling direct interrogation of oxidative substrate utilisation, mitochondrial function, redox homeostasis, and metabolic adaptability under both basal and oxidative stress conditions. Using integrated bioenergetic profiling, redox measurements, imaging-based phenotyping, and transcriptomic analyses, we show that glucose-free RPE maintain robust oxidative metabolism, enhanced mitochondrial performance, and improved redox homeostasis while preserving epithelial identity and function. Importantly, we demonstrate that adaptive glycolytic activation following oxidative injury is supported by coordinated transcriptional and functional evidence in lactate-conditioned RPE, and by preserved inducible glycolytic capacity in pyruvate-conditioned RPE, whereas glucose-conditioned RPE fail to mount any glycolytic response despite continuous glucose availability. Together, these findings establish substrate environment as a critical determinant of RPE bioenergetics and stress resilience, reveal preserved oxidative competence as a prerequisite for genuine metabolic flexibility, and provide a framework for modelling early metabolic dysfunction in AMD.

## Results

### Embryonic stem cell derived RPE maintain morphological and functional characteristics across metabolic substrates

To model the metabolic milieu of the native subretinal space, where RPE are exposed to abundant lactate secreted by photoreceptors as a primary carbon source, hESC-derived RPE were cultured in oxidative substrates 10 mM pyruvate or 20 mM sodium lactate (concentration selection detailed in Methods) after day 30 of differentiation and maturation. hESC-RPE cultured in standard 10 mM glucose served as controls. All three substrate conditions supported the formation of characteristic hexagonal cobblestone RPE monolayers with continuous ZO-1-positive tight junctions and robust nuclear expression of the RPE-specific transcription factor OTX2. Expression of the visual cycle enzyme RPE65 and the apical membrane cytoskeletal marker EZRIN was also preserved under all conditions, confirming maintenance of RPE molecular identity irrespective of substrate **(Figure 1A).** Transepithelial electrical resistance (TEER) increased progressively and epithelial polarity over 8 weeks under all substrate conditions. However, pyruvate-conditioned RPE attained lower absolute TEER values compared with glucose- and lactate-conditioned cells, indicating a substrate-dependent difference in barrier maturation rate despite equivalent morphological fidelity and RPE marker expression **(Figure 1B).** Flow cytometric analysis demonstrated low levels of PR outer segment (POS)-positive cells in unfed controls and 4°C-treated samples, whereas incubation at 37°C resulted in a substantial increase in POS uptake across all substrate conditions. Uptake efficiencies exceeded 90% in glucose-, pyruvate-, and lactate-treated RPE cultures, suggesting that POS internalisation occurs efficiently regardless of the primary metabolic substrate provided. The pronounced reduction in uptake at 4°C supports the conclusion that POS uptake is an energy-dependent cellular process **(Figure 1C)**. Polarized secretion of VEGF (preferentially basolateral) and PEDF (preferentially apical) was maintained across all substrates, demonstrating preserved epithelial polarity and trophic secretory function regardless of metabolic carbon source **(Figure 1D, E).** Collectively, these findings establish that mature hESC-RPE can be maintained long term in oxidative substrate-conditioned culture conditions that promote a native-like oxidative metabolic state, without loss of epithelial identity or specialised function. These cultures provide a platform to investigate how substrate availability influences RPE metabolism independent of differentiation status.

**Figure 1.**
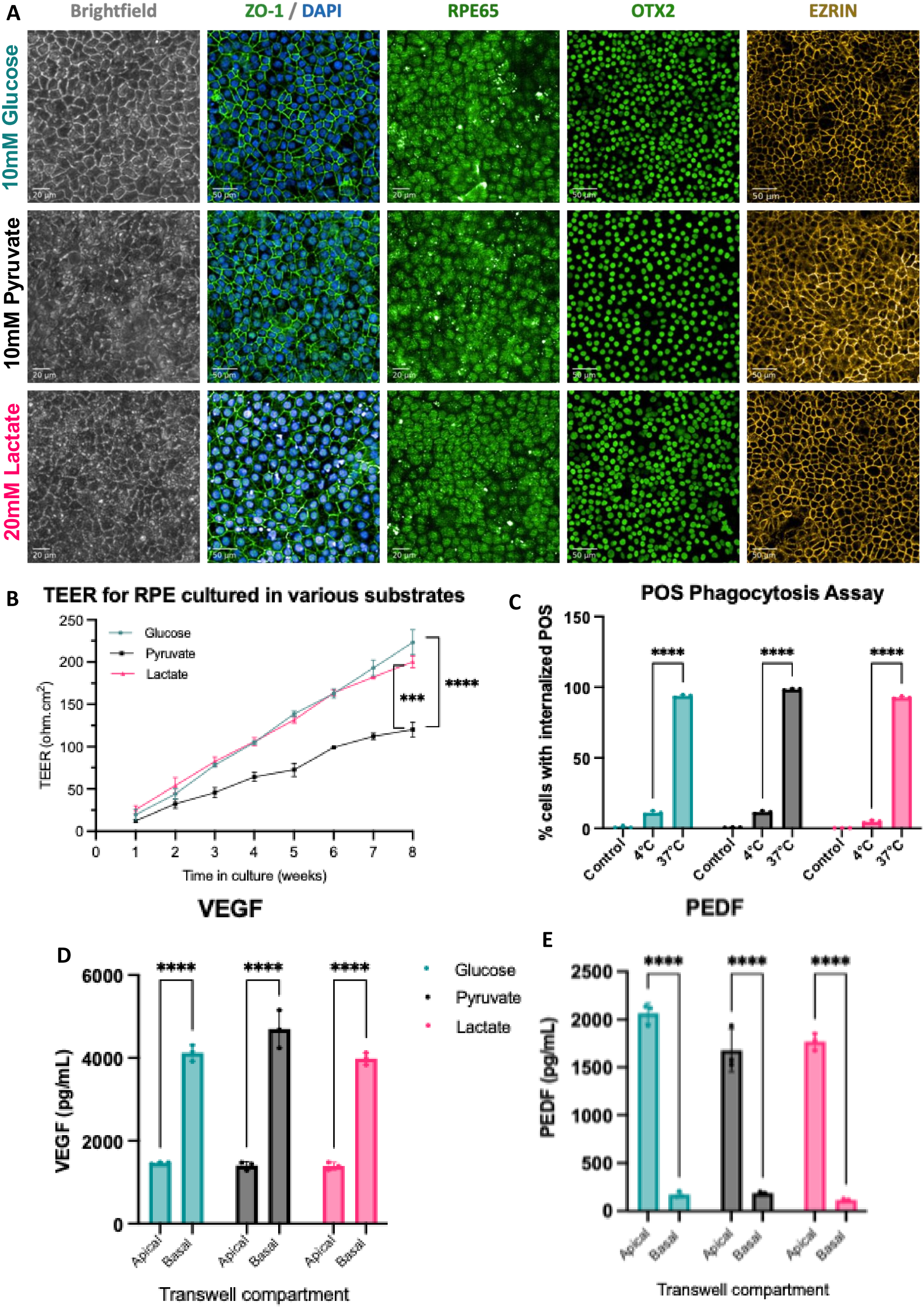
| Embryonic stem cell-derived RPE maintain structural and functional characteristics across metabolic substrates. **(A)** Representative bright-field and immunofluorescence images of hESC-RPE cultured in media containing 10 mM glucose, 10 mM pyruvate, or 20 mM lactate. Cells were stained for ZO-1, RPE65, OTX2, and EZRIN. Scale bars: 20 µm (bright field, RPE65), 50 µm (ZO-1, OTX2, EZRIN). **(B)** Transepithelial electrical resistance (TEER) of RPE monolayers cultured under glucose-, pyruvate-, or lactate-conditioned conditions over 8 weeks. Data are presented as mean ± SD. **(C)** Photoreceptor outer segment (POS) phagocytosis assay. RPE cells were incubated with fluorescently labelled POS under unfed, 4°C, or 37°C conditions. POS uptake was quantified by flow cytometry and expressed as the percentage of POS-positive cells. Data are presented as individual biological replicates with mean ± SD. **(D–E)** Polarised secretion of VEGF (**D**) and PEDF (**E**) measured in apical and basolateral Transwell compartments. Data are presented as mean ± SD. Statistical analyses were performed using two-way ANOVA followed by Tukey’s multiple-comparisons test. *\*P* < 0.05, **P < 0.01, *\*\*\*P* < 0.001, ****P < 0.0001.

### Glucose-free substrate conditioning promotes oxidative metabolism in stem cell-derived RPE

Having confirmed structural and functional equivalence across conditions, we next characterised the metabolic phenotype of substrate-conditioned RPE using Seahorse extracellular flux analysis. Mitochondrial stress test revealed markedly elevated oxygen consumption rates (OCR) in pyruvate– and lactate-conditioned RPE relative to glucose-conditioned cells at baseline and across respiratory state following addition of the mitochondrial uncoupler carbonyl cyanide-4-(trifluoromethoxy)phenylhydrazone (FCCP) **(Figure 2A).** Quantification revealed higher mitochondrial respiratory activity in glucose-free conditions, with direct comparisons demonstrating significant increases in basal respiration, ATP-linked respiration, maximal respiration, and spare respiratory capacity relative to glucose-conditioned RPE **(Figure 2B-E**; **Figure 4S(i)B-E)**, collectively indicating a shift towards Oxphos as the predominant ATP-generating pathway. Conversely, glycolytic stress test demonstrated that extracellular acidification rate (ECAR) responses to exogenous glucose and the subsequent oligomycin-induced glycolytic maximum were substantially lower in pyruvate– and lactate-conditioned RPE **(Figure 2F).** This was further accompanied with significant reduction of both glycolysis and glycolytic capacity in oxidative substrates relative to glucose-conditioned cells **(Figure 2G, H).** Extracellular L-lactate accumulation following Oxphos inhibition was substantially greater in glucose-conditioned RPE, indicating a greater reliance on glycolytic metabolism and increased diversion of carbon flux toward lactate production when mitochondrial respiration is impaired **(Figure 2I)**. In contrast, lactate– and pyruvate-conditioned RPE exhibited markedly less lactate accumulation, consistent with their reduced basal glycolytic activity.

**Figure 2.**
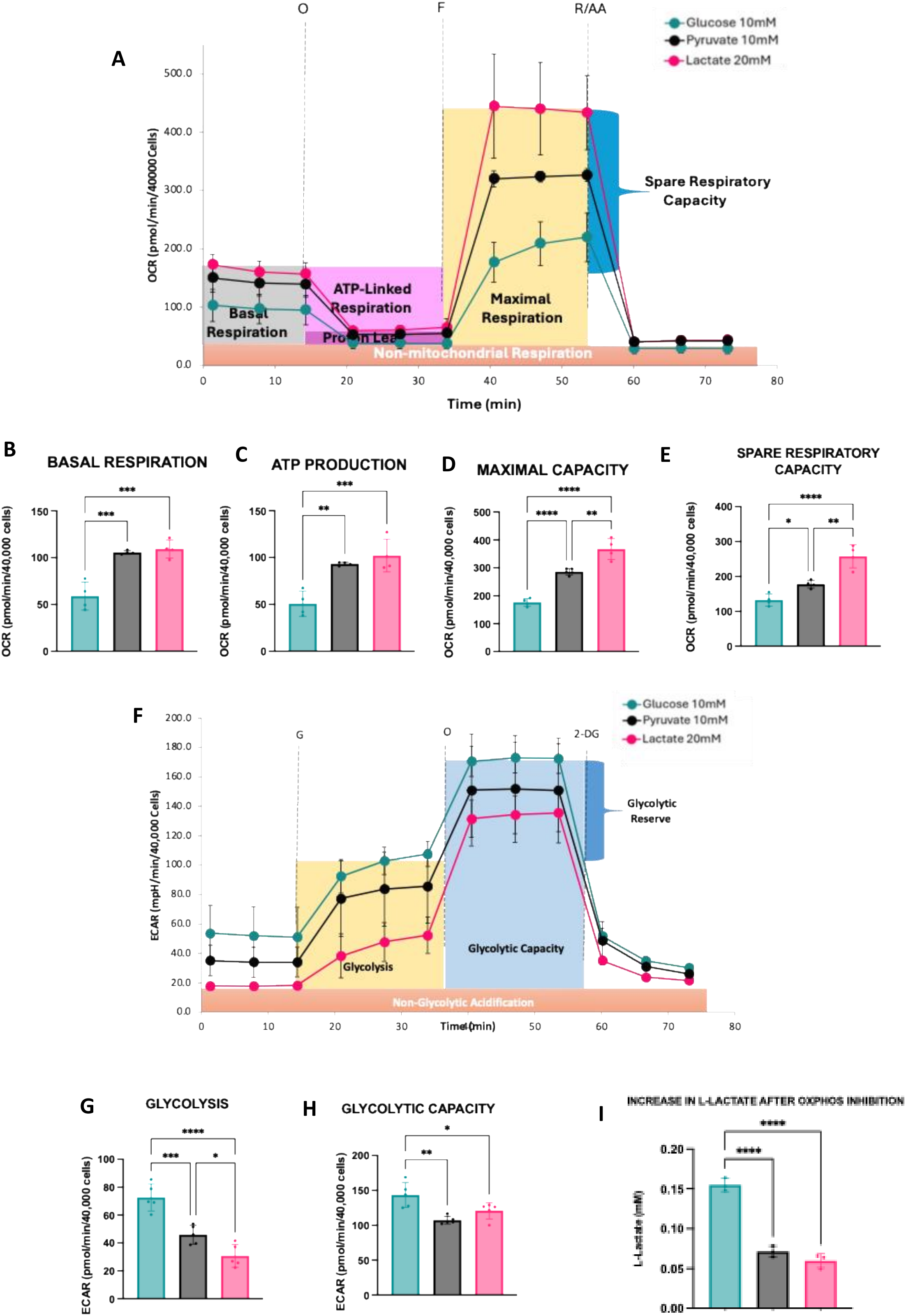
| Glucose-free substrate conditioning promotes oxidative metabolism in stem cell-derived RPE. **(A)** Seahorse mitochondrial stress test showing oxygen consumption rate (OCR) traces of RPE cultured in glucose, pyruvate, or lactate. OCR was measured following sequential injection of oligomycin (O), FCCP (F), and rotenone/antimycin A (R/A). **(B–E)** Quantification of basal respiration (**B**), ATP-linked respiration (**C**), maximal respiration (**D**), and spare respiratory capacity (SRC; **E**). **(F)** Seahorse glycolytic stress test showing extracellular acidification rate (ECAR) traces following sequential injection of glucose (G), oligomycin (O), and 2-deoxy-D-glucose (2-DG). **(G–H)** Quantification of glycolysis (**G**) and glycolytic capacity (**H**). **(I)** Extracellular lactate concentration measured in conditioned medium following pharmacological inhibition of oxidative phosphorylation. Data are presented as mean ± SD. Statistical analyses were performed using one-way ANOVA followed by Tukey’s multiple-comparisons test. *\*P* < 0.05, **P < 0.01, *\*\*\*P* < 0.001, ****P < 0.0001.

At the level of mitochondrial homeostasis, oxidative substrate conditioning was associated with significantly elevated mitochondrial membrane potential (TMRE fluorescence) **(Figure 2SA),** consistent with enhanced mitochondrial activity and maintenance of a highly polarised mitochondrial network. Basal mitophagy was modestly lower in glucose-free conditions **(Figure 2SB)**, suggesting that improved mitochondrial integrity reduces the requirement for autophagic turnover of damaged organelles. Reduced basal mitophagy gene expression could alternatively reflect reduced mitophagic capacity; however, the retention of mitophagy-associated transcripts in oxidative-conditioned cells following oxLDL challenge **(Figure 4S(ii)C)** is more consistent with preserved inducible flux than with a constitutive deficit. Consistent with this improved mitochondrial state, total cellular ROS was significantly reduced in pyruvate– and lactate-conditioned RPE relative to glucose-conditioned cells **(Figure 2SC),** indicating reduced oxidative burden despite greater reliance on oxidative metabolism. Together, these data establish that oxidative substrate conditioning fundamentally reprogrammes hESC-RPE bioenergetics toward a high-Oxphos, low-glycolysis metabolic profile that more closely recapitulates the known oxidative metabolism of native RPE in the subretinal space.

To determine whether substrate-conditioned RPE had become genuinely dependent on their respective carbon sources for mitochondrial fuel, we performed a substrate oxidation assay using UK5099, a selective inhibitor of the mitochondrial pyruvate carrier (MPC). The key principle of this assay is that the extent to which UK5099 suppresses OCR, both at basal respiratory rates (acute response) and at FCCP-uncoupled maximal capacity, directly reports the degree of cellular dependence on MPC-mediated pyruvate import for mitochondrial respiration. A large OCR collapse indicates that the cell is highly reliant on that substrate and lacks compensatory fuel alternatives; a small or absent response indicates that respiration is sustained through UK5099-insensitive pathways such as cytosolic glycolysis-linked metabolism or β-oxidation **(Figure 3A)**.

**Figure 3.**
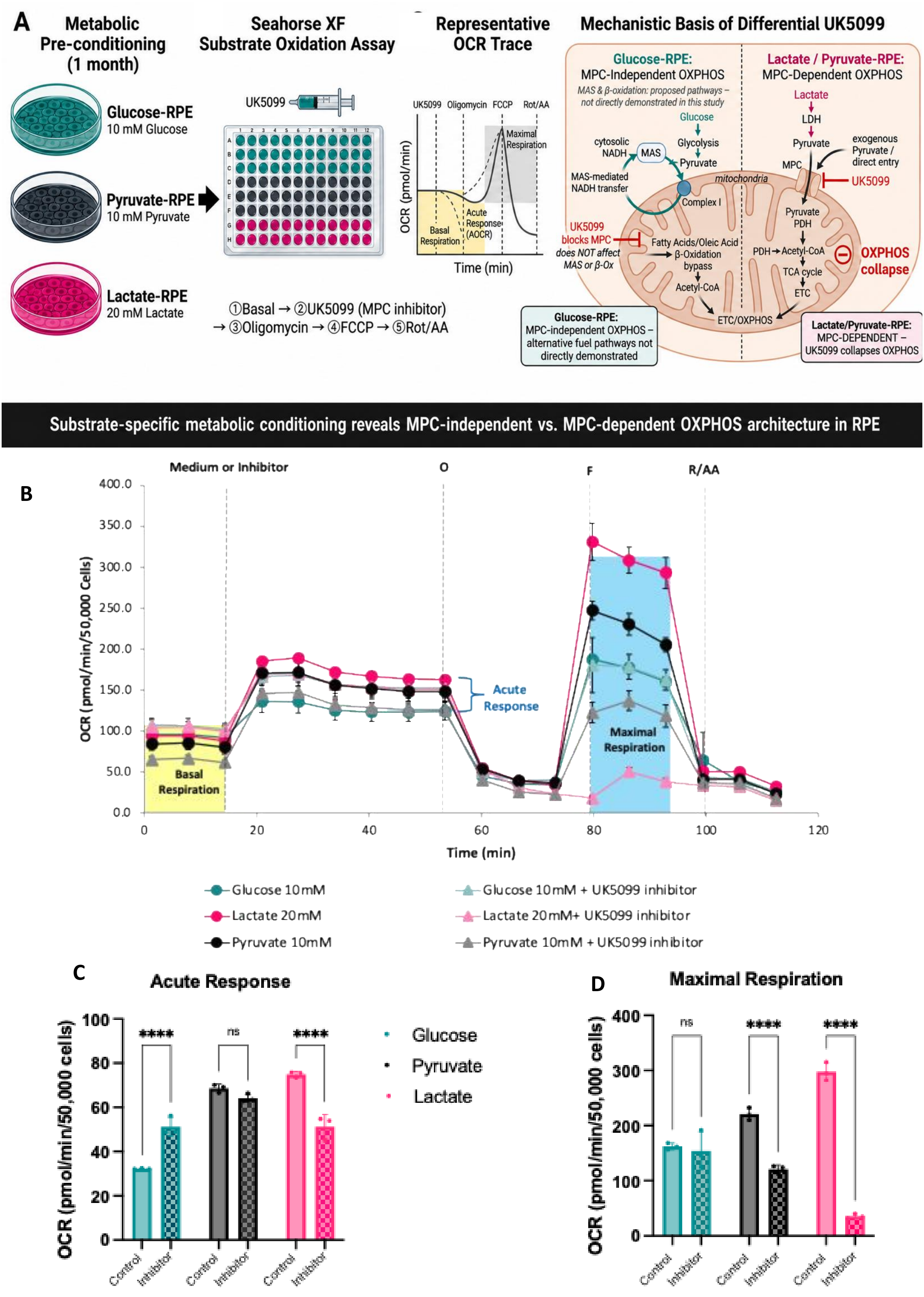
| Substrate oxidation stress test reveals differential dependence on mitochondrial pyruvate transport in metabolically conditioned RPE. **(A)** Experimental overview of the Seahorse XF substrate oxidation assay. RPE were conditioned for 4 weeks in glucose (10 mM), pyruvate (10 mM), or lactate (20 mM) prior to analysis. OCR was measured following sequential injection of UK5099 (mitochondrial pyruvate carrier inhibitor), oligomycin (O), FCCP (F), and rotenone/antimycin A (R/A). Schematic illustrating the proposed basis of differential UK5099 sensitivity in glucose– and oxidative substrate-conditioned RPE. Putative contributors to MPC-independent respiration, including the malate-aspartate shuttle (MAS) and fatty acid oxidation, are shown as proposed mechanisms and were not directly assessed in this study. **(B)** Representative OCR traces of glucose-, pyruvate-, and lactate-conditioned RPE in the presence or absence of UK5099. **(C)** Quantification of the acute OCR response following UK5099 injection. **(D)** Quantification of maximal respiration following FCCP uncoupling in the presence or absence of UK5099. Data are presented as mean ± SD. Statistical analyses were performed using two-way ANOVA followed by Tukey’s multiple-comparisons test. *\*P* < 0.05, **P < 0.01, *\*\*\*P* < 0.001, ****P < 0.0001.

**Figure 4(i).**
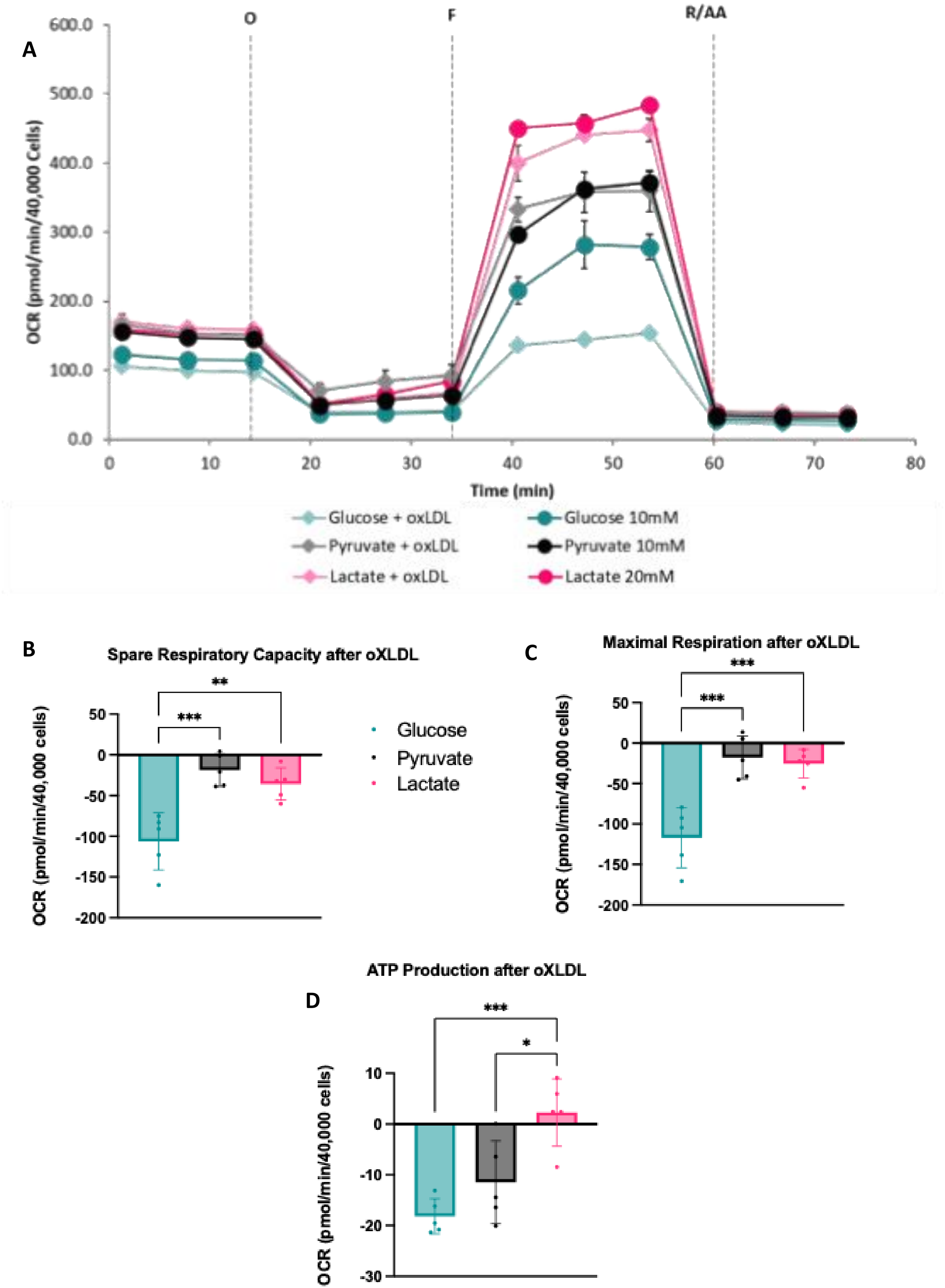
| Oxidative substrate conditioning preserves mitochondrial bioenergetic function following oxLDL challenge. **(A)** Representative Seahorse mitochondrial stress test oxygen consumption rate (OCR) traces for RPE cultured in glucose (10 mM), pyruvate (10 mM), or lactate (20 mM) under basal conditions or following oxLDL exposure. OCR was measured following sequential injection of oligomycin (O), FCCP (F), and rotenone/antimycin A (R/A). **(B–D)** Change in spare respiratory capacity (SRC; **B**), maximal respiration (**C**), and ATP production (**D**) following oxLDL treatment relative to the corresponding substrate-specific baseline. Data are presented as mean ± SD. Statistical analyses were performed using two-way ANOVA followed by Tukey’s multiple-comparisons test. *\*P* < 0.05, **P < 0.01, *\*\*\*P* < 0.001, ****P < 0.0001.

**Figure 4(ii).**
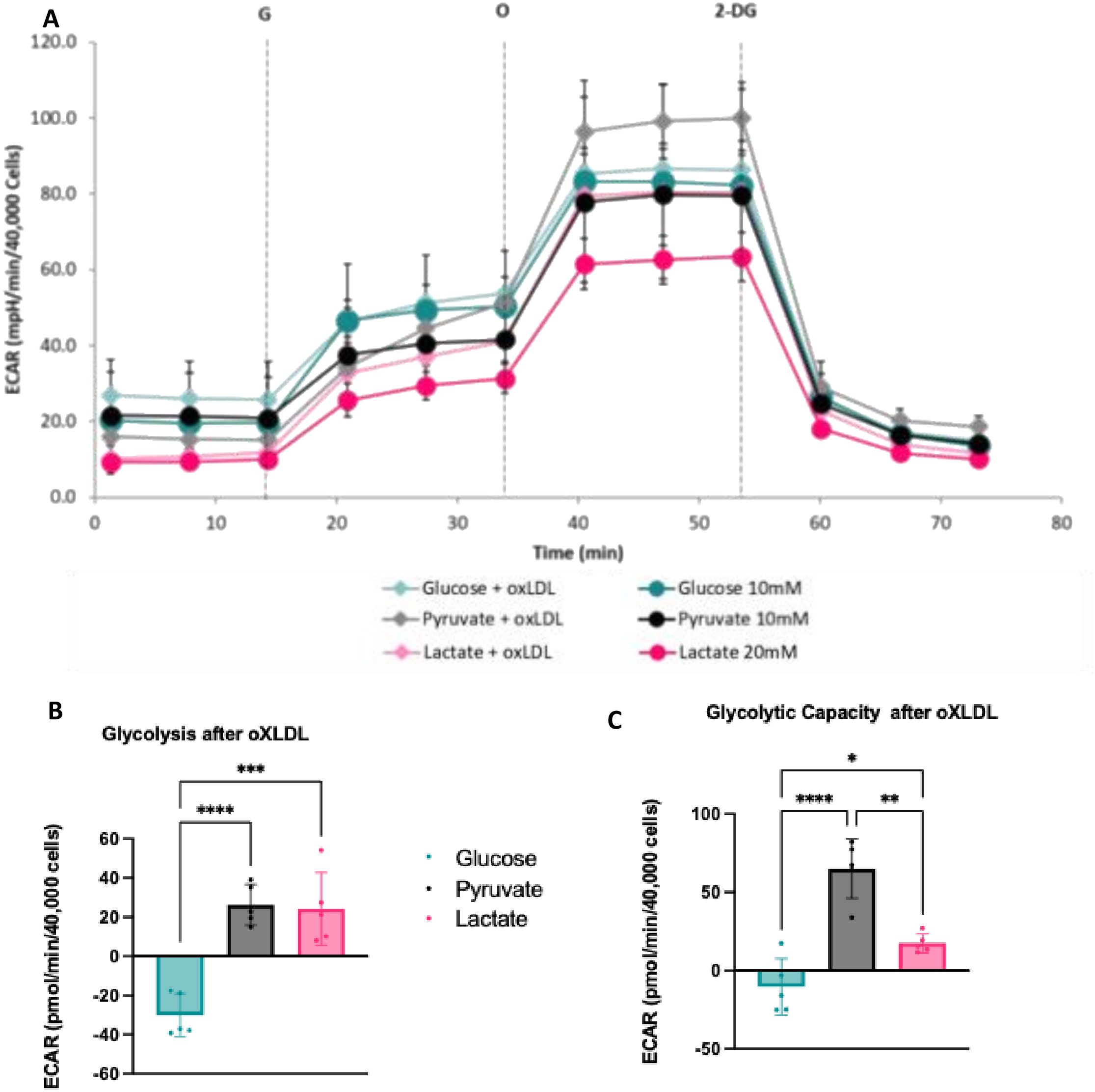
| Oxidative substrate conditioning preserves inducible glycolytic capacity following oxLDL challenge. **(A)** Representative Seahorse glycolytic stress test extracellular acidification rate (ECAR) traces for RPE cultured in glucose (10 mM), pyruvate (10 mM), or lactate (20 mM) under basal conditions or following oxLDL exposure. ECAR was measured following sequential injection of glucose (G), oligomycin (O), and 2-deoxy-D-glucose (2-DG). **(B–C)** Change in glycolysis (**B**) and glycolytic capacity (**C**) following oxLDL treatment relative to the corresponding substrate-specific baseline. Data are presented as mean ± SD. Statistical analyses were performed using two-way ANOVA followed by Tukey’s multiple-comparisons test. *\*P* < 0.05, **P < 0.01, *\*\*\*P* < 0.001, ****P < 0.0001.

Applying this framework, glucose-conditioned RPE showed a minimal acute response to UK5099 and maintained near-identical maximal respiration in the presence and absence of inhibitor **(Figure 3B,D).** This pattern indicates that glucose-RPE are not substantially dependent on MPC-mediated pyruvate entry for mitochondrial respiration; blocking pyruvate import is readily compensated, consistent with their primary reliance on cytosolic glycolytic flux and the availability of UK5099-insensitive fuel routes. The acute response is defined as the change in OCR within the basal respiration period immediately following MPC inhibition and therefore reflects the fraction of resting mitochondrial respiration dependent on MPC-mediated substrate utilisation. A notable feature of the glucose-conditioned acute response warrants further consideration. Whereas lactate– and pyruvate-conditioned RPE exhibited a pronounced reduction in the acute response following UK5099 injection, glucose-conditioned RPE showed a transient increase in OCR immediately after UK5099 injection **(Figure 3C).** This response suggests that mitochondrial respiration in glucose-conditioned cells is supported by pathways that remain functional despite blockade of mitochondrial pyruvate import. One possible explanation is continued reliance on the Malate-Aspartate Shuttle (MAS), which transfers glycolytically derived reducing equivalents to the electron transport chain independently of MPC. More broadly, these findings indicate that glucose-conditioned RPE retain MPC-independent mechanisms capable of supporting mitochondrial respiration. Potential contributors include transfer of glycolytically-derived reducing equivalents via the MAS and fatty acid β-oxidation. However, directly establishing their relative contributions will require metabolic tracing beyond the scope of the present study. The response contrasts sharply with the immediate OCR suppression observed in lactate– and pyruvate-conditioned RPE and further supports the conclusion that glucose-conditioned cells retain an MPC-independent mode of mitochondrial fuelling.

Lactate– and pyruvate-conditioned RPE also exhibited a severe collapse of FCCP-stimulated maximal respiration when MPC was blocked **(Figure 3D)** with the ±UK5099 OCR traces diverging dramatically under uncoupled conditions in both oxidative substrate groups. This pattern reveals that these cells have become highly dependent on MPC-mediated pyruvate import as their dominant mitochondrial fuel pathway. For lactate-conditioned RPE, this dependency reflects the metabolic route through which lactate is used: cytosolic lactate dehydrogenase (LDH) converts lactate to pyruvate, which is then imported via MPC into the mitochondrial matrix and converted to Acetyl-CoA for TCA cycle entry and Oxphos. Blocking MPC severs this entire fuel supply chain, leaving the cell without a functional substitute. Pyruvate-conditioned RPE are similarly vulnerable, as exogenous pyruvate is directly dependent on MPC for mitochondrial access. Together, these data show that prolonged oxidative substrate conditioning rewires hESC-RPE metabolism towards MPC-dependent mitochondrial fuel utilisation. Consequently, lactate and pyruvate become the principal fuels sustaining Oxphos, more closely aligning cellular metabolism with that proposed for native RPE.

### Glucose-free substrate conditioning promotes metabolic flexibility and stress resilience in oxLDL-challenged hESC-RPE

To understand whether substrate conditioning affects response of hESC-RPE to oxidative stress, substrate-conditioned cells were challenged with disease-relevant pro-oxidant. To model lipid stress in AMD, RPE was exposed to oxidized low-density lipoprotein (oxLDL), an AMD-relevant lipid oxidative stressor, consistent with the oxidized lipid species identified in drusen and sub-RPE deposits^42,43^. oxLDL has been implicated in several pathological processes associated with AMD, including lipid dysregulation, mitochondrial dysfunction, oxidative stress, complement activation leading to RPE degeneration^44–46^. Unlike generic oxidants such as H₂O₂, oxLDL provides a physiologically relevant stressor that more closely reflects the lipid-rich microenvironment encountered by RPE during disease progression. Oxidative stress exposure resulted in a marked decline in mitochondrial function in glucose-conditioned RPE, with significant reduction in ATP-linked respiration, maximal respiration and spare respiratory capacity (SRC) **[Figure 4(i)A-D].** In contrast, pyruvate– and lactate-conditioned RPE retained significantly higher respiratory activity following oxLDL. Notably, lactate-conditioned cells maintained positive ATP production under stress **[Figure 4(i)D].** To determine whether the superior respiratory performance of glucose-free substrate-conditioned RPE reflected genuine resilience rather than higher baseline OCR alone, respiratory parameters following oxLDL exposure were normalized to their respective substrate-specific baselines **(Figure 4S(i)A).** Glucose-conditioned RPE exhibited the largest proportional decline across all respiratory metrics, including ATP production (∼23%), maximal respiration (∼45%), and spare respiratory capacity (∼61%). In contrast, lactate– and pyruvate-conditioned RPE showed substantially smaller reductions, with lactate-conditioned cells maintaining ATP production above baseline and exhibiting only modest declines in maximal respiration and spare respiratory capacity. These findings indicate that oxidative substrate-conditioned RPE are proportionally less affected by oxLDL stress and therefore exhibit genuine bioenergetic resilience rather than simply benefiting from a larger baseline respiratory reserve. Examination of absolute OCR values confirmed this pattern **(Figure 4S(i)B-E).** Although lactate– and pyruvate-conditioned RPE displayed higher respiratory capacity at baseline, they also retained significantly greater basal respiration, ATP production, maximal respiration, and spare respiratory capacity following oxLDL challenge. Together, these data demonstrate that glucose-free substrate conditioning not only elevates baseline mitochondrial performance but also reduces the magnitude of respiratory impairment induced by oxidative stress.

OxLDL treatment also resulted in different glycolytic responses between substrate conditions. Glucose-conditioned RPE failed to induce glycolysis following oxidative treatment. In contrast, both pyruvate– and lactate-conditioned RPE exhibited significant increases in glycolysis and glycolytic capacity after oxLDL exposure **[Figure 4(ii)A-C],** indicating preserved inducible glycolytic capacity following mitochondrial stress; in lactate-conditioned RPE this was further supported by coordinated transcriptional induction of glycolytic switch genes providing independent evidence of glycolytic activation in the culture environment (presented in later sections).

Measurements of intracellular stress and mitochondrial quality control supported these bioenergetic findings. Following oxLDL exposure, total cellular ROS increased approximately ten-fold in glucose-conditioned RPE than in pyruvate– or lactate-conditioned cultures **[Figure 4S(ii)A)].** Likewise, mitochondrial ROS was lower in glucose-free substrates post oxLDL exposure **[Figure 4S(ii)B].** oxLDL also impaired mitophagy to a greater extent in glucose-conditioned RPE, whereas lactate-conditioned cultures retained significantly higher mitophagic activity and pyruvate-conditioned cells showed an intermediate response **[Figure 4S(ii)C].**

Structural preservation showed varied responses across the three substrate conditions. Immunofluorescence analysis revealed marked disruption of ZO-1 organization in glucose-conditioned RPE following oxLDL treatment, whereas pyruvate– and lactate-conditioned cultures retained substantially greater epithelial integrity **[Figure 4S(iii)A].** Consistent with these observations, cell viability was significantly higher in oxidative substrate-conditioned RPE, with lactate-conditioned cells showing the greatest protection, followed by pyruvate-conditioned cultures **[Figure 4S(iii)B].** Notably, these structural and viability studies were conducted using a higher oxLDL concentration (75 µg/mL) than that used for Seahorse and transcriptomic experiments (50 µg/mL), allowing evaluation of whether the protective effects of glucose-free conditioning were maintained under more severe oxidative stress.

Collectively, these findings demonstrate that long-term conditioning in lactate or pyruvate enhances resistance to oxLDL-induced mitochondrial dysfunction and enables adaptive glycolytic responses which are transcriptionally driven in lactate-conditioned RPE, and reflecting preserved inducible capacity in pyruvate-conditioned cells. However, this capability to induce glycolysis is absent in glucose-conditioned RPE despite the continuous availability of glucose.

### Transcriptomic signatures associated with metabolic conditioning and oxLDL challenge

To gain mechanistic insight into the molecular basis of substrate-dependent stress resilience, we performed bulk RNA sequencing of RPE cultured under each metabolic condition at baseline and following oxLDL challenge. Data quality was confirmed by high intra-condition replicate correlation and clear separation of experimental groups by principal component analysis. Hierarchical clustering of pairwise Pearson correlation coefficients further demonstrated robust grouping of all six experimental conditions, indicating high transcriptional reproducibility across replicates.

A. Gene module score analysis of the *RPE Characteristics* panel revealed substrate-dependent differences in both RPE identity and extracellular matrix (ECM) regulation **(Figure 5A).** This panel comprises three submodules: (a) *RPE Identity*, representing core RPE functional and identity genes; (b) *ECM Remodelling*, representing matrix metalloproteinases and other matrix-remodelling effectors; and (c) *ECM Deposition*, representing genes involved in collagen, fibronectin and basal lamina synthesis. *ECM Deposition* and *ECM Remodelling* were included because maintenance of Bruch’s membrane and extracellular matrix homeostasis is a fundamental physiological function of the RPE. Alterations in matrix turnover are closely linked to RPE health, photoreceptor support, and age-related retinal disease.

**Figure 5.**
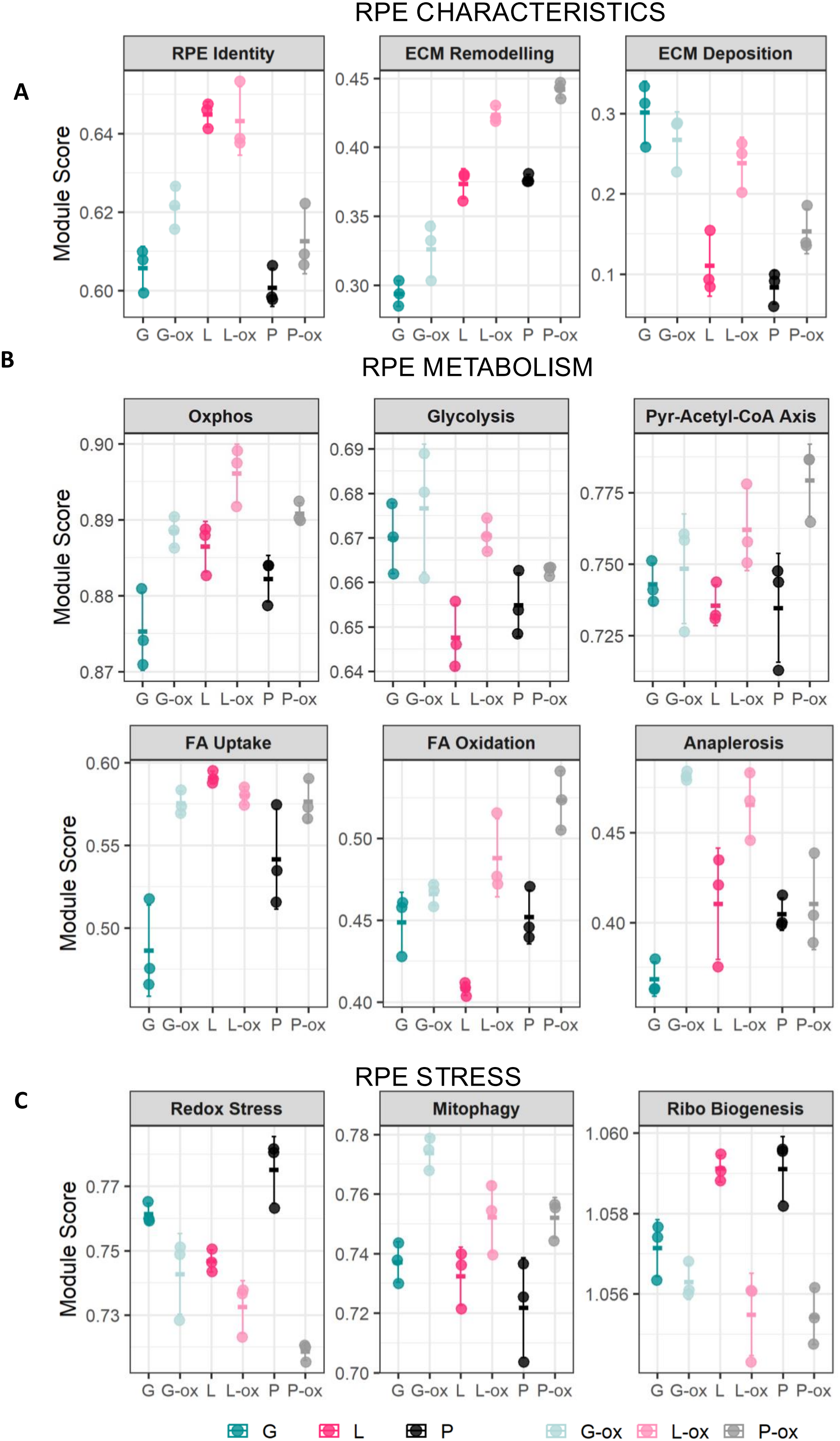
| Metabolic substrate conditioning alters transcriptional programmes associated with RPE characteristics, metabolism, and stress responses. **(A)** ssGSEA-based gene module scores for RPE Characteristics across glucose (G), lactate (L), and pyruvate (P) conditions under basal and oxLDL-treated states. Submodules include RPE Identity, ECM Remodelling, and ECM Deposition. **(B)** ssGSEA-based gene module scores for RPE Metabolism. Submodules include Oxphos, Glycolysis, Pyruvate-Acetyl-CoA Axis, FA Uptake, FA Oxidation, and Anaplerosis. **(C)** ssGSEA-based gene module scores for RPE Stress Response. Submodules include Redox Stress, Mitophagy, and Ribosome Biogenesis.

RPE Identity scores were highest in lactate-conditioned RPE at baseline and remained elevated following oxLDL challenge, indicating maintenance of a robust RPE transcriptional state under both homeostatic and stress conditions. Glucose– and pyruvate-conditioned RPE exhibited lower baseline identity scores and showed only modest changes following oxLDL exposure.

In contrast, the ECM modules displayed striking divergence across substrate conditions. ECM Deposition scores were highest in glucose-conditioned RPE at baseline (∼0.33). Although oxLDL induced a modest reduction in this score (∼0.27), glucose-conditioned cells remained among the most deposition-biased conditions overall. Concurrently, ECM Remodelling scores remained comparatively low in glucose-RPE, indicating limited transcriptional engagement of matrix turnover pathways. Lactate– and pyruvate-conditioned RPE exhibited substantially lower ECM Deposition scores at baseline (∼0.09-0.10). Following oxLDL exposure, deposition scores increased modestly in both groups (L-ox ∼0.22; P-ox ∼0.16). However, these changes occurred alongside the strongest induction of ECM Remodelling observed across all conditions (L-ox ∼0.43; P-ox ∼0.45). Thus, increased matrix synthesis in oxidative substrate-conditioned cells was accompanied by a proportionally greater increase in remodelling activity.

Consequently, oxidative substrate-conditioned RPE displayed a balanced ECM response characterised by low baseline deposition and strong stress-induced remodelling. In contrast, glucose-conditioned RPE maintained relatively high deposition signatures with comparatively limited remodelling activity. This shift in the relationship between matrix deposition and matrix turnover suggests that metabolic substrate availability influences not only RPE stress responses but also the transcriptional mechanisms governing extracellular matrix homeostasis.

B. The *RPE Metabolism* panel comprised six submodules describing major aspects of cellular fuel utilisation: *Oxphos* representing electron transport chain components; *Glycolysis* representing expression of glycolytic enzymes; *Pyruvate-Acetyl-CoA Axis* representing pathways linking pyruvate utilisation to TCA-cycle entry; *FA Uptake* and *FA Oxidation*, representing lipid acquisition and β-oxidation pathways, respectively; and *Anaplerosis* representing pathways that replenish TCA-cycle intermediates through alternative carbon sources such as glutamine, fatty acids and other non-pyruvate substrates. These modules collectively capture the major transcriptional pathways governing carbon entry into the TCA cycle and the generation of mitochondrial reducing equivalents required to support oxidative phosphorylation.

*Anaplerosis* showed the clearest separation between substrate conditions, among all metabolism modules. Glucose-conditioned RPE exhibited the lowest anaplerosis scores at baseline (∼0.37), whereas lactate– and pyruvate-conditioned cells maintained substantially higher values (∼0.41-0.43) **(Figure 5B)**. Following oxLDL challenge, anaplerosis increased in all conditions, with the largest induction in glucose-conditioned RPE, which reached the highest scores overall, followed by lactate-conditioned RPE; pyruvate-conditioned RPE showed only a modest increase. Since anaplerotic pathways replenish TCA-cycle intermediates, these findings are consistent with enhanced transcriptional capacity for anaplerotic metabolism in glucose-free substrate-conditioned RPE. This correlates with lowest *Oxphos* module scores in glucose-conditioned RPE and highest in lactate-conditioned cells under both basal and stressed conditions. In contrast, the *Pyruvate-Acetyl-CoA Axis* displayed substantially less separation between substrate conditions at baseline. Oxidative substrate-conditioned RPE nevertheless maintained expression of this module following oxLDL challenge, with pyruvate-conditioned RPE exhibiting the highest scores (∼0.78). Together, these findings indicate sustained transcriptional representation of both mitochondrial carbon-entry pathways and TCA-cycle maintenance programmes in oxidative substrate-conditioned RPE.

A further distinction emerged in pathways regulating lipid utilisation. Lactate-conditioned RPE displayed the highest *FA Uptake* scores at baseline (∼0.59), yet one of the lowest FA Oxidation scores (∼0.41). Following oxLDL exposure, however, *FA Oxidation* increased substantially in both lactate– and pyruvate-conditioned cells, with pyruvate-conditioned RPE reaching the highest FA Oxidation score observed across all conditions (∼0.58). In contrast, glucose-conditioned RPE showed only a comparatively modest increase in FA Oxidation following stress. Together, these findings indicate that oxidative substrate-conditioned RPE exhibit the greatest stress-associated induction of FA Oxidation programmes, despite marked differences in baseline FA Uptake activity.

The *Glycolysis* module further supports the functional bioenergetic responses observed in Seahorse analyses. Glucose-conditioned RPE exhibited the highest glycolytic scores at baseline (∼0.67), whereas lactate-conditioned RPE exhibited the lowest (∼0.64). However, post oxLDL challenge, glycolysis scores failed to increase in glucose conditioned cells, whereas lactate– and pyruvate-conditioned RPE showed an increase in glycolysis score. This transcriptional pattern closely paralleled the functional bioenergetic data, in which oxidative substrate-conditioned RPE retained inducible glycolytic capacity following oxLDL challenge whereas glucose-conditioned cells failed to increase glycolytic activity.

Collectively, these data indicate that oxidative substrate conditioning promotes transcriptional programmes consistent with enhanced anaplerotic, oxidative metabolic, and lipid utilisation capacity, whereas glucose-conditioned RPE maintain a comparatively glycolysis-dominant transcriptional signature with limited adaptive remodelling under stress.

C. The *RPE Stress* panel **[Figure 5C]** comprises three modules representing complementary aspects of the cellular stress response: Redox Stress, Mitophagy, and Ribosome Biogenesis. *Redox Stress* captures antioxidant and oxidative stress-response pathways, *Mitophagy* captures genes involved in selective mitochondrial quality control, and *Ribosome Biogenesis* captures expression of ribosomal proteins and rRNA-processing machinery required to sustain protein synthesis. Ribosome Biogenesis was included as a measure of translational capacity and anabolic competence, both of which are highly sensitive to cellular energetic state and influence the ability of cells to execute adaptive stress responses.

*Redox Stress* scores exhibited relatively modest variation across substrate conditions. Although oxLDL challenge generally reduced module scores, lactate-conditioned RPE maintained a stress-response profile comparable to glucose-conditioned cells, indicating no evidence of exaggerated transcriptional oxidative stress signalling despite greater reliance on mitochondrial metabolism **(Figure 5C).** In contrast, pyruvate-conditioned RPE showed a more pronounced reduction in Redox Stress scores following oxLDL challenge.

More subtle differences were observed in the *Mitophagy* module. Glucose-conditioned RPE exhibited the highest basal mitophagy module scores, whereas lactate-conditioned RPE showed lower scores. Following oxLDL exposure, mitophagy module scores were maintained across all groups, with a modest increase in lactate-conditioned cells. These findings indicate relatively stable expression of genes associated with mitochondrial quality control despite oxidative challenge.

The clearest divergence was observed in the *Ribosome Biogenesis* module. At baseline, lactate– and pyruvate-conditioned RPE exhibited higher ribosome biogenesis scores than glucose-conditioned cells. Following oxLDL exposure, scores declined in the oxidative substrate-conditioned groups, whereas glucose-conditioned RPE showed only a modest reduction, indicating differential regulation of translational programmes during oxidative stress adaptation.

### Metabolic conditioning shapes RPE identity transcriptional responses to oxLDL

Analysis of the RPE Identity panel revealed substantial differences in transcriptional responses to oxLDL challenge in various substrates **(Figure 6A).** This panel consists of modules associated with RPE functions such as *Visual cycle, Ion transport, Phagocytosis, Trophic factor production*, *Transcriptional regulation*, and *Tight-junction maintenance*. The most significant result was the extent of transcriptional remodelling observed in glucose-conditioned RPE following stress. However, the direction of these changes differed across modules. Visual Cycle scores exhibited the largest decline following oxLDL exposure in glucose-conditioned RPE, falling from the highest baseline levels among all substrate conditions to among the lowest after stress. In contrast, Ion Transport, Phagocytosis, Trophic Factor, Transcription Factor, and Tight Junction & Polarity modules all increased substantially in glucose-conditioned RPE following oxLDL challenge.

**Figure 6.**
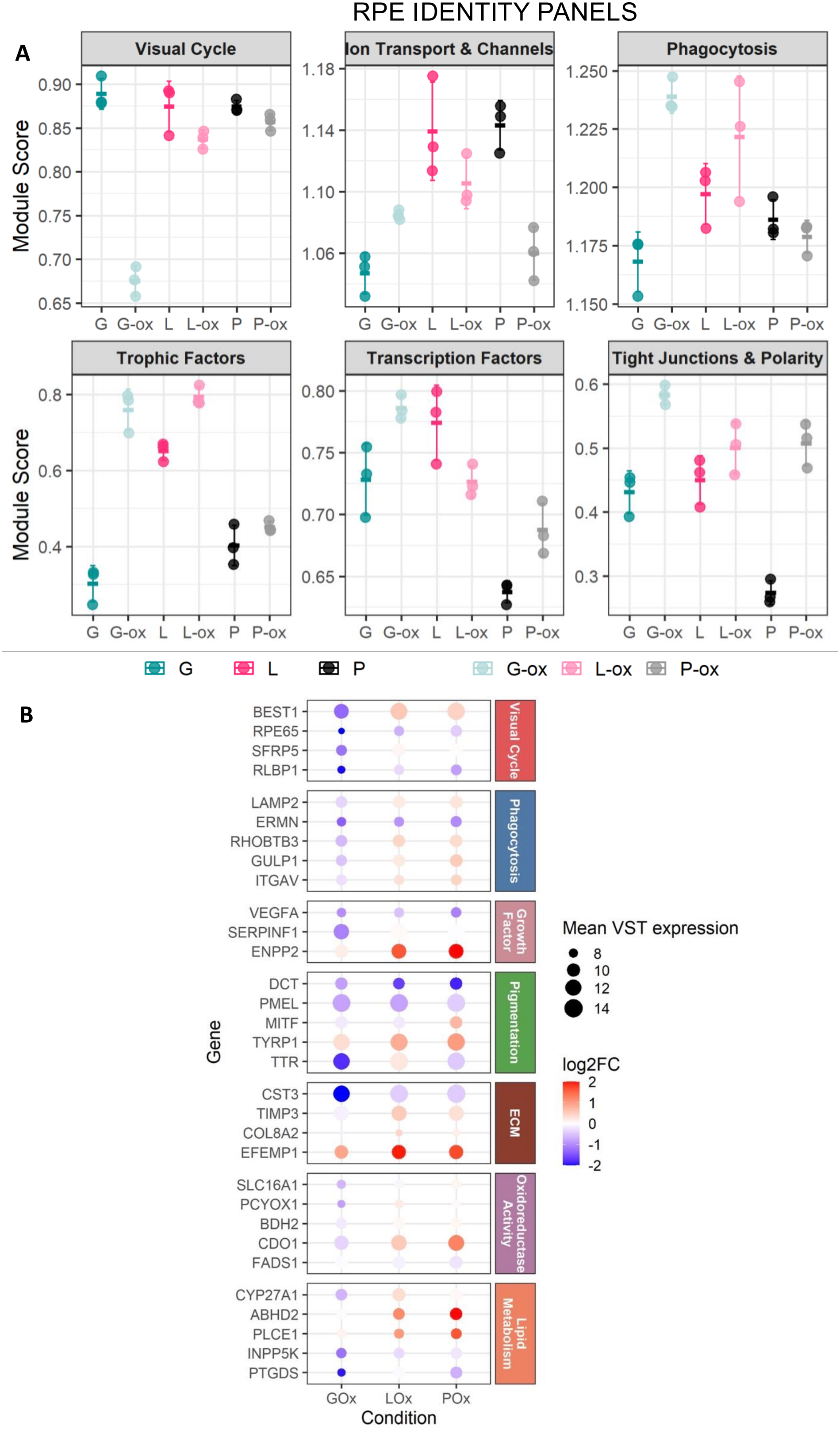
| Substrate-specific transcriptional responses of RPE identity programmes following oxLDL challenge. **(A)** ssGSEA-based gene module scores for RPE identity-associated programmes across glucose (G), lactate (L), and pyruvate (P) conditions under basal and oxLDL-treated states. Modules include Visual Cycle, Ion Transport and Channels, Phagocytosis, Trophic Factors, Transcription Factors, and Tight Junctions and Polarity. **(B)** Dot plot of individual RPE identity-associated gene expression across G-ox, L-ox, and P-ox conditions. Colour scale represents log2 fold-change relative to the corresponding substrate-matched baseline condition. Dot size represents mean variance-stabilised (VST) expression.

**Figure 7.**
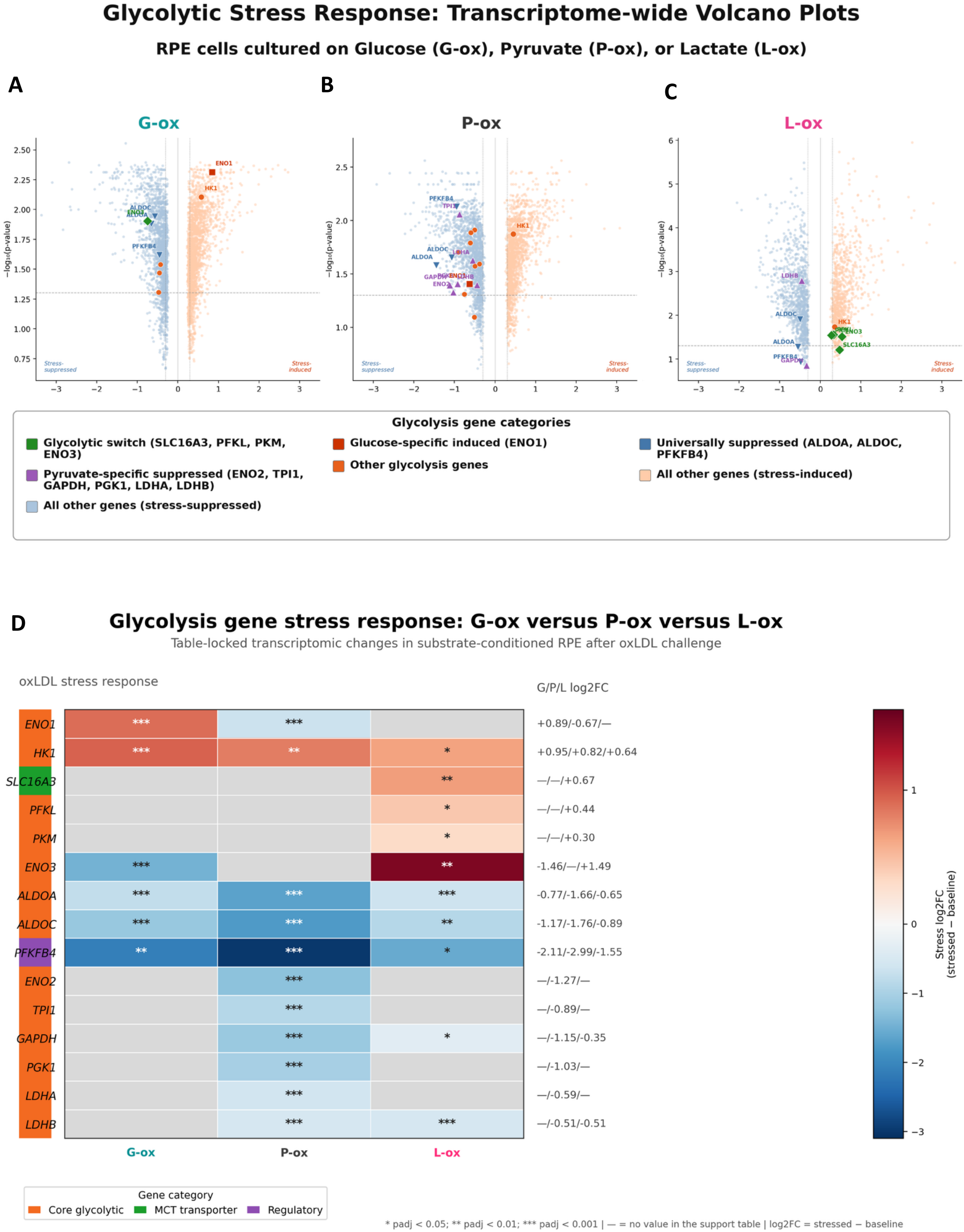
| Substrate-dependent regulation of glycolytic gene expression following oxLDL challenge. **(A–C)** Volcano plots showing differential gene expression following oxLDL exposure in glucose-conditioned (**A**), pyruvate-conditioned (**B**), and lactate-conditioned (**C**) RPE. Glycolysis-associated genes are highlighted and annotated. Horizontal dashed lines indicate the FDR-adjusted significance threshold (q < 0.05), and vertical dashed lines indicate |log₂ fold-change| = 1. **(D)** Heatmap showing log₂ fold-change in glycolysis-associated genes following oxLDL exposure relative to the corresponding substrate-matched baseline condition. Colour scale represents log₂ fold-change.

By comparison, lactate– and pyruvate-conditioned RPE exhibited comparatively stable transcriptional profiles. Most identity-associated modules were maintained at relatively high baseline levels and showed only modest changes following oxLDL exposure. Rather than undergoing large transcriptional shifts, oxidative substrate-conditioned cells largely preserved pre-existing expression patterns across multiple aspects of RPE identity.

Analysis of individual RPE-associated genes broadly mirrored the module-level findings **(Figure 6B).** Visual cycle genes *(BEST1, RPE65, SRFP5, RLBP1),* phagocytosis-associated genes *(LAMP2, ERMN, RHOBTB3, GULP1, ITGAV),* trophic factors *(VEGFA, SERPINF1, ENPP2),* pigmentation genes *(DCT, PMEL, MITF, TYRP1),* extracellular matrix genes (*CST3, TIMP3, COL8A2, EFEMP1*), and lipid metabolism genes (*SLC16A1, PCYOX1, BDH2, CDO1, FADS1, CYP27A1, ABHD2, PLCE1, INPP5K, and PTGDS)* all demonstrated substrate-dependent responses to oxLDL. Consistent with the module analysis, glucose-conditioned RPE generally exhibited the largest stress-associated transcriptional changes, whereas lactate- and pyruvate-conditioned RPE maintained comparatively stable expression across these functional gene categories, indicating greater preservation of the RPE transcriptional landscape under stress.

Differential expression analysis further highlighted marked differences in the scale of transcriptional remodelling across substrate conditions following oxLDL challenge. Glucose-conditioned RPE exhibited the largest response (933 baseline-enriched and 832 stress-enriched DEGs), pyruvate-conditioned RPE showed an intermediate response (838 baseline-enriched and 858 stress-enriched DEGs), and lactate-conditioned RPE exhibited the most restrained transcriptional response (398 baseline-enriched and 422 stress-enriched DEGs) **(Figure 6S(i)).** Across all conditions, oxLDL induced antioxidant and stress-response genes including *NQO1* and *HSPA5*, while suppressing mitochondrial genes such as *COX4I2*. Collectively, these data indicate that lactate-conditioned RPE require substantially less transcriptional remodelling in response to stress than glucose– or pyruvate-conditioned cells.

qPCR validation of selected metabolic and stress-response genes confirmed the substrate-dependent transcriptional trends identified by RNA sequencing **[Figure 6S(ii)].** Lactate- and pyruvate-conditioned RPE exhibited increased expression of genes involved in mitochondrial maintenance (*TFAM*), lipid metabolism (*ACACA*), and glucose transport (*GLUT1*) relative to glucose-conditioned cells following oxLDL challenge. Differential regulation of oxidative stress *(NFE2L2)* and energy-sensing (*PRKAB1*) pathways was also observed across substrate conditions. These findings validate transcriptomic signatures associated with metabolic conditioning.

### OxLDL sensing, complement regulation, and substrate-conditioned glycolytic adaptability in RPE: transcriptional and functional evidence

To determine whether the substrate-dependent differences in inducible glycolytic capacity observed following oxLDL challenge were reflected at the transcriptional level, we examined glycolytic gene regulation and innate immune signaling across glucose-, lactate-, and pyruvate-conditioned RPE. Volcano plot analysis of glucose-conditioned RPE following oxLDL exposure demonstrated a sparse glycolytic transcriptional response **(Figure 7A).** Only two glycolytic genes were significantly induced: *ENO1* (log2FC +0.85), which was specific to glucose-conditioned RPE, and HK1 (log2FC +0.58), which was induced across all substrate conditions. In contrast, *ALDOA, ALDOC,* and *ENO3* were down regulated under stress, while expression of majority glycolytic enzymes remained stable. This pattern is inconsistent with a coordinated glycolytic induction response. Pyruvate-conditioned RPE exhibited a distinct transcriptional profile characterised by suppression of multiple glycolytic genes, including *ENO2, TPI1, GAPDH, PGK1, LDHA, ALDOA, ALDOC,* and *PFKFB4* **(Figure 7B).** Despite broad suppression of glycolytic genes, pyruvate-conditioned RPE retained the capacity to increase ECAR following oxLDL challenge **(Figure 4(ii)B-C),** indicating preservation of inducible glycolytic capacity despite limited transcriptional activation of glycolytic pathways. In contrast, lactate-conditioned RPE mounted a coordinated glycolytic transcriptional response following oxLDL challenge **(Figure 7C).** Key glycolytic switch genes including *SLC16A3, PFKL, PKM,* and *ENO3* were induced specifically in L-ox and were absent or suppressed in G-ox and P-ox. This transcriptional pattern was consistent with the increase in ECAR observed in lactate-conditioned RPE **(Figure 4(ii)B-C).** Heatmap analysis highlighted these substrate-specific patterns of glycolytic gene regulation, with coordinated induction of glycolytic switch genes in lactate-conditioned RPE, minimal glycolytic transcriptional activation in glucose-conditioned RPE, and broad glycolytic gene suppression in pyruvate-conditioned RPE **(Figure 7D).** To determine whether these substrate-dependent differences extended to upstream stress sensing and inflammatory pathways, we examined expression of oxLDL receptor and complement-related genes **(Figure 7S(i)).** The canonical oxLDL receptor OLR1 was not detected under any condition. Instead, RPE expressed multiple scavenger and endolysosomal receptors including *SCARB1, SCARB2, LDLR,* and *COLEC12,* with substrate-dependent expression patterns. Following oxLDL exposure, classical complement components C1R and C1S were induced in all three conditions but showed substantially greater induction in lactate– and pyruvate-conditioned RPE. This response was accompanied by coordinated induction of complement regulatory genes including *CLU, C4BPB, CD55,* and *PROS1.* Collectively, these data demonstrate substrate-dependent differences in inducible glycolytic capacity and innate immune signaling following oxLDL challenge. Lactate-conditioned RPE exhibited coordinated induction of glycolytic genes together with increased ECAR, whereas glucose-conditioned RPE showed limited glycolytic transcriptional remodelling. Pyruvate-conditioned RPE retained inducible glycolytic capacity despite broad suppression of glycolytic genes. In parallel, oxidative substrate-conditioned RPE exhibited greater induction of complement-associated genes together with complement regulatory factors than glucose-conditioned RPE, indicating distinct innate immune responses to oxLDL challenge.

### Oxidative substrate conditioning aligns the hESC-RPE transcriptome with native human RPE

To determine whether metabolic conditioning promotes a transcriptional state more closely resembling native human RPE, transcriptomic profiles of substrate-conditioned hESC-RPE cultures were compared with publicly available healthy donor RPE datasets. Correlation analysis demonstrated that pyruvate– and lactate-conditioned hESC-RPE exhibited greater transcriptional similarity to donor-derived RPE than glucose-conditioned cultures **(Figure 8).** This trend was observed across both donor cohorts in two independent transcriptome datasets, with oxidative substrate-conditioned cultures consistently showing stronger positive correlations with native RPE transcriptomes than cells maintained under conventional glucose-based conditions.

**Figure 8.**
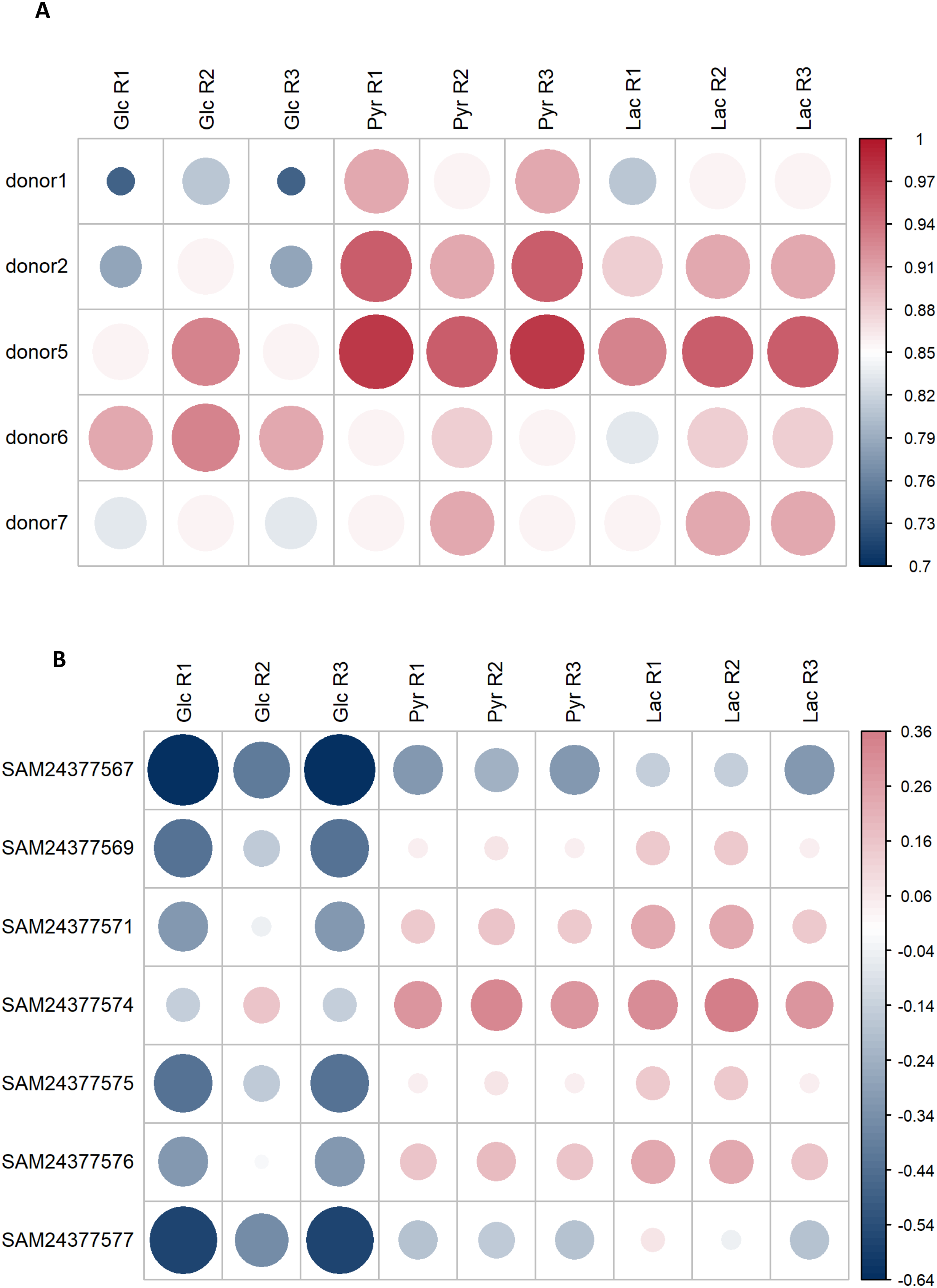
| Transcriptomic similarity between metabolically conditioned hESC-RPE and native human donor RPE. **(A)** Pearson correlation analysis comparing transcriptomic profiles of glucose-conditioned (Glc), pyruvate-conditioned (Pyr), and lactate-conditioned (Lac) hESC-RPE cultures with five healthy human donor RPE populations extracted from healthy donor human retinal single-cell transcriptomic datasets. Circle size and colour intensity represent the magnitude of the Pearson correlation coefficient. **(B)** Correlation analysis between substrate-conditioned hESC-RPE cultures and an independent healthy donor RPE transcriptomic dataset. Pyruvate– and lactate-conditioned cultures exhibit stronger positive correlations with donor-derived RPE profiles than glucose-conditioned cultures.

Together, these findings indicate that oxidative substrate conditioning promotes a transcriptomic profile that more closely resembles native human RPE. These data support the concept that recreating the oxidative metabolic environment of the subretinal space in vitro enhances the physiological relevance of hESC-RPE cultures and may improve their utility for disease modelling and cell-based therapeutic applications.

## Discussion

### Metabolic conditioning addresses a fundamental limitation of conventional RPE culture systems

*In vivo*, RPE exists within a metabolically specialized environment that differs fundamentally from *in vitro* cell culture system^19,21^. Native RPE relies predominantly on oxidative metabolism and utilizes photoreceptor-derived lactate together with fatty acids generated through photoreceptor outer-segment ^6,22,38^ turnover to meet its substantial energetic demands and maintain outer retinal homeostasis. Despite these insights, glucose remains the principal carbon source in most stem cell-derived RPE culture systems. Consequently, standard glucose-rich media may impose a bioenergetic state that differs substantially from the native outer retina and obscure physiologically relevant metabolic perturbations associated with ageing, stress adaptation, and disease progression^35^. While conventional quality-control metrics such as morphology, pigmentation, TEER, protein expression, and polarized VEGF/PEDF secretion are routinely assessed, the influence of long-term substrate availability on the metabolic identity of differentiated RPE has received comparatively little attention.

Studies in various non-retinal cell types such as astrocytes, neurons, skeletal muscle cells, and cardiomyocytes have shown that using oxidative substrates increases cells’ reliance on mitochondrial metabolism and can alter their stress response^34,35^. These studies collectively suggest that substrate availability can shape fundamental aspects of cellular identity by establishing distinct metabolic states. Within the RPE field, studies by Kanow and colleagues^19^, together with subsequent metabolic tracing investigations, have established that lactate serves as a major metabolic currency exchanged between photoreceptors and RPE, supporting a model in which oxidative metabolism is central to mature RPE physiology. More recent studies have demonstrated that nutrient modifications in culture media can lead to distinct metabolic, transcriptional, and structural changes in RPE cells.^47,48^ Distinct culture conditions produce RPE populations with divergent metabolic signatures, ECM expression profiles, and barrier properties, highlighting substrate availability as a major determinant of cellular state. However, these investigations were largely confined to baseline metabolic characterization and did not aim to recapitulate *in vivo* metabolic milieu or determine whether substrate-defined metabolic states differ in their capacity to respond to AMD-relevant oxidative stress.

The present study was designed to address this gap. Rather than examining acute metabolic adaptation, we investigated whether sustained glucose-free conditioning with relevant native-like oxidative substrates establish stable metabolic states that alter the response of mature hESC-RPE to oxidative injury. By integrating bioenergetic profiling, substrate oxidation assays, oxLDL stress modelling, transcriptomic analyses, and comparison with native human RPE, we show that metabolic substrate availability influences not only baseline bioenergetics but also the pathways engaged during stress adaptation. Collectively, these findings identify oxidative substrate conditioning as a candidate strategy for generating metabolically resilient hESC-RPE with enhanced oxidative metabolism akin to native RPE, with potential implications for the pre-clinical optimization of cell therapy products for AMD. Hence, metabolic conditioning can determine RPE phenotype and suggest that substrate environment represents a previously unrecognized variable in disease modelling and regenerative medicine.

### Glucose-free substrate conditioning promotes oxidative metabolism while preserving RPE identity

At the outset, our findings demonstrate that long-term glucose-free conditioning with lactate or pyruvate is compatible with maintenance of a mature RPE phenotype. Despite complete glucose withdrawal for one month, both oxidative substrate conditions retained characteristic cobblestone morphology, pigmentation, expression of canonical RPE markers, and polarized secretion of VEGF and PEDF, indicating that glucose is not required for sustained maintenance of differentiated hESC-RPE. These observations are further supported by the transcriptomic data, where baseline RPE Identity module scores were maintained or enhanced in oxidative substrate-conditioned cells relative to glucose-cultured RPE. Importantly, glucose withdrawal was not equivalent to global nutrient deprivation. All substrate conditions were maintained in the same DMEM/F12-based formulation containing amino acids, vitamins, trace elements, and alternative carbon sources such as proline that are known to contribute to native RPE metabolism. The principal experimental manipulation was therefore replacement of glucose with lactate or pyruvate as the dominant carbon substrate, allowing the effects of metabolic substrate preference to be examined independently of broader changes in media composition.

Across the six RPE identity modules examined, lactate– and pyruvate-conditioned RPE exhibited comparable or higher scores than glucose-conditioned cells in several modules at baseline, with the largest difference after oxLDL exposure observed in the Visual Cycle module. This enrichment was driven primarily by increased expression of several retinoid-associated transport, signaling, and lipid-processing genes, including *RBP7, ELOVL1, HSD17B11, FABP3*, and *FABP5*, rather than uniform upregulation of all canonical visual-cycle enzymes. These findings suggest that oxidative substrate conditioning supports broader retinoid-processing and lipid-handling programmes associated with mature RPE function. Given the substantial energetic demands of retinoid trafficking and recycling, the enrichment of this module is consistent with the enhanced mitochondrial phenotype observed in oxidative substrate-conditioned cells.

The principal phenotypic difference observed at baseline was the reduction in TEER in pyruvate-conditioned RPE. Importantly, this occurred despite preserved morphology, increased expression of RPE identity genes, robust mitochondrial respiration, and strong resilience to subsequent stress challenge, indicating that reduced TEER does not necessarily reflect impaired epithelial integrity. The substrate specificity of this phenotype argues against a simple glucose-dependency mechanism, as lactate-conditioned cultures were similarly glucose-free yet achieved TEER values comparable to glucose-grown controls. Likewise, energetic insufficiency is unlikely given the high respiratory capacity of pyruvate-conditioned cells. A more plausible explanation may involve differences in cytoplasmic redox balance. Unlike lactate-conditioned RPE, in which LDH-mediated lactate oxidation continuously contributes to cytosolic NAD⁺ regeneration, pyruvate enters mitochondria directly via MPC and largely bypasses cytoplasmic NADH-oxidizing reactions. While further studies using direct NAD⁺/NADH measurements are required, these observations raise the possibility that substrate-specific redox regulation influences epithelial barrier maturation independently of mitochondrial ATP production. More broadly, the dissociation between TEER and multiple measures of metabolic fitness suggests that barrier resistance alone may not fully capture the physiological state of cultured RPE.

Substrate availability also influenced extracellular matrix programmes. Glucose-conditioned RPE exhibited greater ECM deposition signatures, whereas oxidative substrate-conditioned cells displayed relatively higher ECM remodelling activity. This distinction was reflected by increased expression of several basement membrane and matrix deposition genes in glucose-conditioned cultures, including *COL4A1, COL4A2, FN1,* and *LAMB1*. Although the functional consequences remain to be determined, these findings suggest that long-term substrate utilisation influences not only bioenergetic organization but also matrix homeostasis, a process highly relevant to Bruch’s membrane remodelling and AMD pathogenesis.

A central finding of our study is that prolonged exposure to glucose-free substrates produces a stable reorganization of mitochondrial fuel utilisation in hESC-RPE. One month of culture in lactate or pyruvate was sufficient to establish a state of pronounced mitochondrial pyruvate carrier (MPC) dependence, closely resembling the oxidative fuel preference proposed for native RPE within the subretinal metabolic ecosystem. In both lactate– and pyruvate-conditioned cells, MPC inhibition caused marked suppression of respiration and near-complete loss of maximal respiratory capacity, demonstrating that mitochondrial metabolism had become strongly reliant on pyruvate entry through MPC. In contrast, glucose-conditioned RPE maintained respiration despite MPC blockade, indicating that these cells remain less dependent on direct mitochondrial pyruvate utilisation. Interestingly, this difference was not explained by reduced capacity for pyruvate oxidation. Expression of all five-pyruvate dehydrogenase (*PDH)* complex subunits *(PDHA1, PDHB, DLAT, DLD, and PDHX)* remained highest in glucose-conditioned RPE, indicating preserved transcriptional investment in pyruvate-to-acetyl-CoA conversion. Despite this, glucose-conditioned RPE displayed the lowest maximal respiration and spare respiratory capacity, suggesting that pyruvate oxidation alone is insufficient to sustain a robust oxidative phenotype.

A complementary explanation emerged from the anaplerosis programme **(Figure 5B).** Unlike pyruvate-derived acetyl-CoA, which enters the TCA cycle without replenishing intermediate pools, anaplerotic pathways restore metabolites that are continuously withdrawn for biosynthetic and regulatory processes. Glucose-conditioned RPE exhibited consistently lower expression of glutamine transport and catabolic genes, including *GLS, GOT2, GLUD1, and SLC38A1*, together with the lowest overall anaplerosis module scores at baseline. In contrast, lactate– and pyruvate-conditioned RPE exhibited greater transcriptional representation of pathways capable of replenishing TCA-cycle intermediates at baseline. These observations are consistent with previous metabolic tracing studies demonstrating that mature RPE utilize diverse mitochondrial substrates beyond glucose and actively support retinal metabolism through intermediary metabolite exchange^24^. Human retinal pigment epithelial cells prefer proline as a nutrient and transport metabolic intermediates to the retinal side showed that proline serves as a major mitochondrial fuel in human RPE^26^. Moreover, proline metabolism has been linked to enhanced reductive carboxylation, improved mitochondrial function, and higher resistance to oxidative stress^25^. Together, these findings support the concept that maintenance of multiple anaplerotic carbon-entry pathways is a defining feature of metabolically mature RPE. Consistent with this interpretation, lactate– and pyruvate-conditioned RPE exhibited the greatest respiratory reserve despite lower expression of several PDH-complex genes. This suggests that sustained oxidative function depends less on pyruvate entry itself than on preservation of the metabolic networks required to maintain TCA-cycle integrity. Together, these findings support a glycolytic sufficiency model in which glucose-conditioned RPE satisfy a substantial proportion of their energetic requirements through glycolysis and therefore invest less heavily in alternative mitochondrial carbon-entry routes. As a consequence, mitochondrial respiration can be maintained under basal conditions but possesses limited capacity to expand when energetic demand increases, resulting in lower maximal respiration and spare respiratory capacity.

Interestingly, the greater ECM deposition signature observed in glucose-conditioned RPE mirrors observations from recent transcriptomic and metabolomic analyses showing that glycolysis-biased RPE display increased extracellular matrix gene expression and enhanced barrier properties^48^, whereas fatty-acid oxidation-biased RPE exhibit a more oxidative metabolic phenotype with stronger visual-cycle characteristics^47^. The convergence of these independently generated datasets suggests that substrate preference may be an important determinant of matrix homeostasis in RPE. While the functional consequences remain unclear, the association between increased glycolytic metabolism and enhanced ECM deposition raises the possibility that long-term metabolic state contributes to extracellular matrix remodelling processes relevant to Bruch’s membrane ageing and AMD pathogenesis.

### Oxidative substrate conditioning preserves metabolic flexibility during oxLDL stress

The most striking finding of this study was that antecedent metabolic state strongly influenced the response to oxLDL. Although all groups were exposed to the same oxidative insult, lactate– and pyruvate-conditioned RPE exhibited greater preservation of mitochondrial function, reduced disruption of RPE identity programmes, and improved maintenance of specialized metabolic pathways compared with glucose-conditioned cells. In contrast, glucose-conditioned RPE underwent the most extensive transcriptional reorganization following oxLDL exposure, displaying coordinated activation of oxidative phosphorylation, fatty-acid uptake, anaplerosis, mitophagy, ribosome biogenesis and multiple stress-response pathways. These observations suggest that susceptibility to oxidative injury is determined not simply by the magnitude of oxidative stress itself, but also by the metabolic architecture established before injury occurs.

A central insight emerging from the integrated bioenergetic and transcriptomic analyses is that resistance to oxLDL was associated with preservation of an existing oxidative metabolic network rather than induction of compensatory pathways after injury **(Figure 9)**. Prior to stress exposure, lactate– and pyruvate-conditioned RPE exhibited enhanced oxidative metabolism, greater fatty-acid uptake and stronger anaplerotic signatures, indicating the establishment of a metabolic architecture capable of sustaining mitochondrial carbon supply and TCA-cycle flux. Following oxLDL challenge, these cells maintained these pathways with comparatively modest transcriptional remodelling.

**Figure 9.**
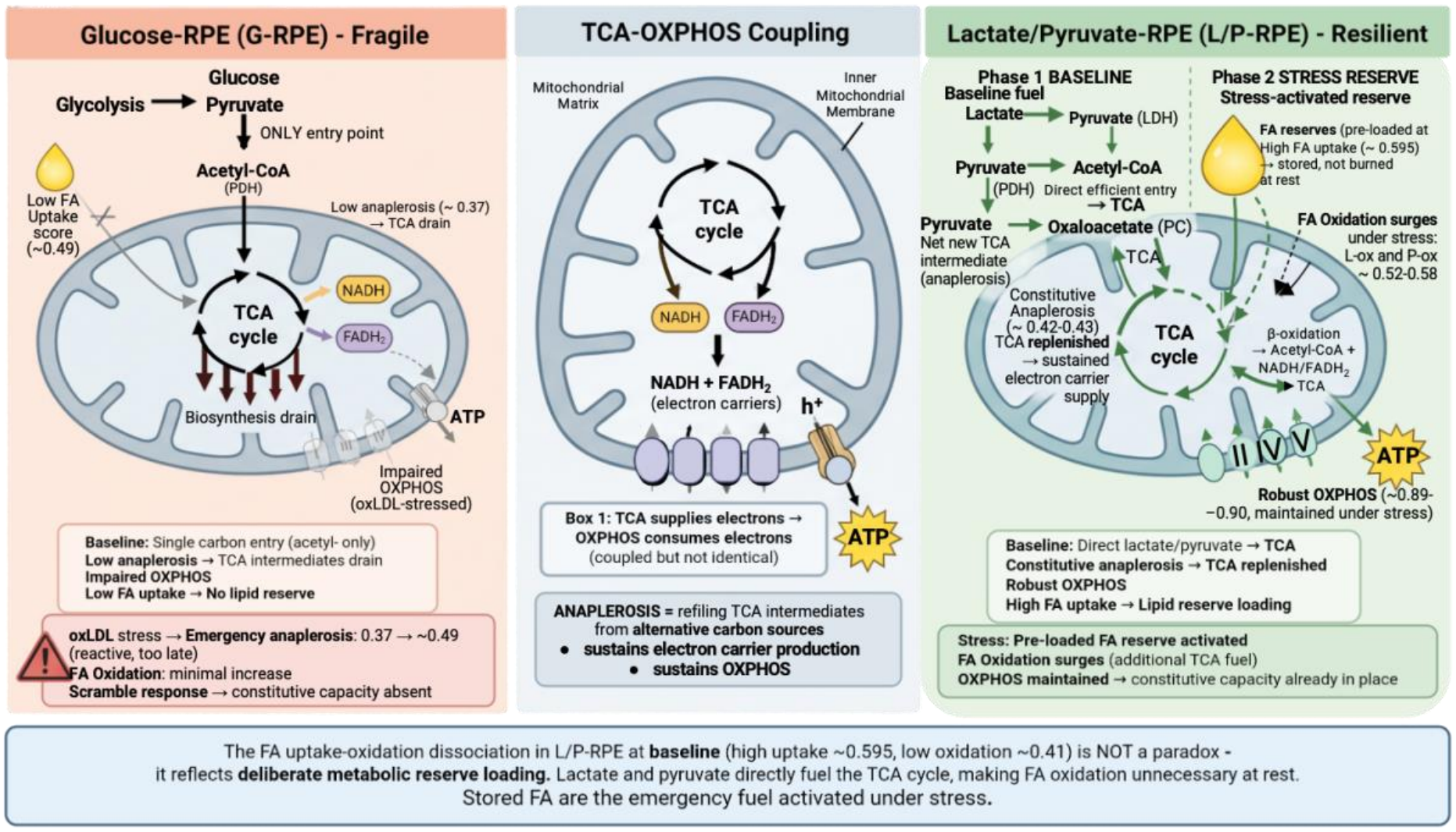
Proposed model linking substrate-directed metabolic conditioning to RPE resilience during oxLDL stress. Long-term exposure to distinct metabolic substrates establishes stable bioenergetic states in hESC-RPE. Under glucose-conditioned conditions (left), RPE exhibit reduced fatty-acid uptake and lower anaplerotic support, resulting in a metabolic architecture that relies predominantly on glycolytic carbon sources. Following oxLDL exposure, impairment of mitochondrial metabolism and depletion of TCA-cycle support triggers widespread compensatory activation of oxidative phosphorylation, fatty-acid uptake, anaplerosis, mitophagy and stress-response pathways. Despite this extensive metabolic remodelling, specialised RPE functions, including visual-cycle activity, are more substantially disrupted. In contrast, lactate– and pyruvate-conditioned RPE (right) establish an oxidative metabolic state characterised by enhanced mitochondrial pyruvate utilisation, elevated fatty-acid uptake and greater anaplerotic replenishment of TCA-cycle intermediates. During oxLDL challenge, reserve lipid substrates are mobilised through fatty-acid oxidation to support mitochondrial metabolism and maintain TCA-cycle flux. Preservation of mitochondrial function reduces the need for extensive compensatory reprogramming and promotes retention of specialised RPE functions, including visual-cycle pathways. Collectively, these findings support a model in which maintenance of TCA-cycle integrity through coordinated anaplerotic, and lipid-supported metabolism preserves metabolic flexibility and enhances resistance to oxidative stress. Created in https://BioRender.com

In contrast, glucose-conditioned RPE demonstrated the largest stress-induced increases across multiple metabolic modules. We propose that the lower baseline representation of anaplerotic pathways in glucose-conditioned cells necessitated a marked compensatory induction of these pathways during oxidative stress, consistent with the pronounced increase in anaplerosis scores observed in glucose-conditioned RPE following oxLDL exposure. As energetic demand increased, these cells were therefore required to activate numerous secondary pathways to restore bioenergetic homeostasis. Conversely, oxidative substrate-conditioned RPE entered stress with pre-existing mechanisms for maintaining TCA-cycle integrity, thereby reducing the need for extensive compensatory reprogramming. This interpretation is supported by the pronounced induction of fatty-acid oxidation observed in lactate– and pyruvate-conditioned cells following oxLDL exposure. The combination of elevated baseline fatty-acid uptake and stress-induced fatty-acid oxidation suggests the availability of a reserve lipid fuel pool that can be mobilized when energetic demand increases, providing an additional source of mitochondrial carbon to sustain oxidative metabolism. Together, these observations identify coordinated maintenance of anaplerotic and lipid-supported mitochondrial metabolism as a major determinant of stress resilience.

The preservation of these metabolic programmes was accompanied by improved retention of specialized RPE functions. Notably, glucose-conditioned RPE exhibited the greatest decline in visual-cycle signatures following oxLDL exposure, whereas oxidative substrate-conditioned cells maintained substantially higher module activity. Given the substantial energetic burden associated with retinoid transport, recycling and processing, maintenance of visual-cycle activity is likely to depend upon preservation of mitochondrial function and metabolic intermediate availability. The greater collapse of visual-cycle programmes in glucose-conditioned cells therefore provides additional evidence that oxLDL-induced mitochondrial dysfunction is accompanied by loss of specialized epithelial function, whereas oxidative substrate conditioning promotes maintenance of physiologically relevant RPE activities under stress.

The fatty-acid metabolism data provide further support for this interpretation. At baseline, lactate– and pyruvate-conditioned RPE exhibited elevated fatty-acid uptake signatures despite relatively modest fatty-acid oxidation. Following oxLDL challenge, however, these cells displayed robust induction of fatty-acid oxidation pathways, consistent with mobilization of pre-existing lipid reserves to support mitochondrial metabolism. In contrast, glucose-conditioned cells showed lower baseline engagement of these pathways and required larger metabolic adjustments following injury. This distinction may be particularly relevant given the intimate relationship between lipid metabolism, retinoid handling and photoreceptor support within the outer retina. The ability to access alternative mitochondrial carbon sources during stress may therefore contribute both to preservation of oxidative metabolism and to maintenance of visual-cycle function.

These findings are consistent with previous studies demonstrating that oxLDL induces mitochondrial dysfunction and metabolic disruption in RPE cells. Multiple reports have shown that oxLDL impairs mitochondrial respiration, promotes oxidative injury and compromises cellular bioenergetics, supporting a central role for mitochondrial dysfunction in RPE degeneration^9,37,43,49,50^. Our findings extend these observations by demonstrating that the severity of oxLDL-induced dysfunction is strongly influenced by the antecedent metabolic state of the cell. Rather than responding uniformly to oxidative injury, oxidative substrate-conditioned RPE retained substantially greater mitochondrial resilience despite equivalent exposure to oxLDL.

The glycolytic findings are also notable when considered in the context of previous oxLDL studies. Tomomatsu et al. reported that glycolytic activation was not observed during the early stages of oxLDL exposure but emerged only after prolonged treatment, suggesting that glycolytic reprogramming develops as a delayed adaptation to sustained mitochondrial dysfunction^37^. Our results are highly consistent with this model. At 24 h following oxLDL challenge, glucose-conditioned RPE displayed evidence of substantial metabolic disruption yet showed little indication of an acute glycolytic transition. Rather than contradicting previous observations, these findings suggest that the cells remain within an early compensatory phase during which mitochondrial dysfunction has developed but glycolytic adaptation has not yet occurred. Importantly, however, the present study differs conceptually from prior oxLDL models. In the Tomomatsu paradigm, glycolytic reprogramming emerged only after extended exposure to pathological stress and occurred in the context of progressive metabolic dysfunction with limited opportunity for functional rescue. In contrast, physiological conditioning with lactate or pyruvate established a metabolically flexible state before injury occurred, reducing the reliance on post-injury adaptation. This distinction is potentially important because it identifies a window for intervention before extensive bioenergetic failure becomes established.

Previous studies have similarly reported glycolytic reprogramming in RPE exposed to non-physiological stressors, including homocysteine-mediated injury^51^, Didanosine (DDI)-associated stress signaling and inflammatory cytokines^52^. Likewise, metabolic reprogramming of the RPE by cytokines associated with AMD demonstrated that inflammatory cytokines can override constitutive glycolytic suppression and drive glycolytic activation in RPE^53^. In these models, glycolysis emerges as a reactive response to injury. In contrast, the present findings indicate that physiological substrate availability itself can shape the metabolic state of RPE before injury occurs, thereby influencing the magnitude of subsequent stress-induced remodelling. Thus, metabolic flexibility appears not merely to be a consequence of stress adaptation but also a property that can be established through prior metabolic conditioning.

The superior resilience of lactate-conditioned RPE is also consistent with previous studies demonstrating protective effects of lactate during oxidative stress in ARPE-19 cells^40^. Those studies reported activation of adaptive stress-response and autophagy pathways following lactate exposure. Our findings extend these observations by suggesting that chronic exposure to lactate does not simply confer acute cytoprotection but instead establishes a durable metabolic state characterised by enhanced mitochondrial function, increased anaplerotic support and improved maintenance of bioenergetic flexibility. In this context, lactate acts not only as an oxidative fuel but also as an critical determinant of cellular metabolic organization.

Collectively, these findings support a model in which metabolic flexibility, rather than activity of any individual pathway, determines the capacity of RPE to withstand oxidative injury. Cells conditioned towards oxidative substrate utilisation entered stress with greater mitochondrial reserve, enhanced anaplerotic support and access to alternative carbon sources, enabling maintenance of oxidative metabolism without extensive compensatory adaptation. Conversely, glucose-conditioned RPE exhibited widespread activation of stress-responsive pathways yet showed evidence of greater underlying bioenergetic disruption. These observations suggest that preservation of TCA-cycle integrity and metabolic flexibility may represent actionable targets for future intervention in AMD-associated stress. More broadly, our findings identify substrate-directed metabolic conditioning as a potentially tractable strategy for enhancing RPE resilience before irreversible mitochondrial dysfunction and loss of specialized cellular function become established.

## Limitations

Several limitations should be considered when interpreting these findings. First, the study was performed using hESC-derived RPE cultured *in vitro* and therefore cannot fully reproduce the complexity of the native subretinal environment. Although lactate and pyruvate are oxidative substrates relevant to native RPE metabolism, substrate availability *in vivo* is dynamic and influenced by metabolic interactions among photoreceptors, RPE and the choroidal circulation. Second, the transcriptomic analyses provide insight into pathway regulation but do not directly quantify metabolic flux. Future studies employing stable-isotope tracing will be required to determine how substrate conditioning alters carbon utilisation through specific mitochondrial and anaplerotic pathways. Finally, oxLDL exposure was examined at a single acute timepoint. Longer-term studies will be necessary to determine whether the metabolic adaptations identified here remain stable during chronic stress conditions more closely resembling AMD progression. Temporal analyses of stress-induced metabolic reprogramming may also help define therapeutic windows during which modulation of substrate utilisation remains capable of preserving mitochondrial function and preventing subsequent loss of specialized RPE activities.

## Conclusion

In summary, this study demonstrates that long-term oxidative substrate conditioning induces a durable reorganization of RPE metabolism characterised by enhanced mitochondrial pyruvate utilisation, increased anaplerotic support and greater metabolic flexibility. To our knowledge, this is the first study to systematically model human stem cell-derived RPE under sustained lactate– and pyruvate-based culture conditions designed to recapitulate native oxidative substrate utilisation, and to demonstrate the resulting effects on mitochondrial function, oxidative stress resilience, and transcriptional similarity to native human RPE. These adaptations were associated with preservation of mitochondrial function, maintenance of specialized RPE programmes and improved resilience to oxLDL-induced stress. Collectively, our findings support a model in which maintenance of TCA-cycle integrity, rather than pyruvate oxidation alone, represents a key determinant of RPE bioenergetic fitness. More broadly, the results demonstrate that substrate availability is not merely a determinant of cellular fuel supply but a powerful regulator of RPE phenotype and stress responsiveness. These observations identify substrate-directed metabolic conditioning as a potentially tractable strategy for enhancing RPE resilience in age-related retinal disease while improving the translational utility of stem cell-derived RPE for disease modelling, drug discovery, and regenerative medicine applications.

## Methods

### 1. Human embryonic stem cell culture and differentiation to retinal pigment epithelium

Human embryonic stem cell-derived retinal pigment epithelium (hESC-RPE) was generated using our previously published directed differentiation and purification protocol^54^. Briefly, H9 hESCs were differentiated through sequential eye-field specification and RPE induction, followed by purification and maturation of pigmented RPE monolayers. Mature hESC-RPE cultures were used for all subsequent metabolic conditioning, functional, and transcriptomic studies.

### 2. Metabolic substrate conditioning

To establish glucose-free culture conditions for mature hESC-derived RPE, differentiated and purified RPE cultures were maintained in substrate-defined media beginning at day 30 of differentiation. Media were prepared using glucose-free DMEM supplemented with all other components of the standard RPE maturation medium.

To identify substrates capable of supporting long-term maintenance of differentiated RPE, cells were cultured for four weeks in media containing sodium pyruvate (1, 5, 10, 15, or 20 mM) or sodium L-lactate (1, 5, 10, 15, or 20 mM), either alone or in combination with oleic acid (200 μM). Standard cultures maintained in 10 mM glucose served as controls. Medium was replaced every 3 days throughout the conditioning period. Following evaluation of cell viability, morphology, RPE marker expression, and bioenergetic function, 10 mM pyruvate and 20 mM sodium L-lactate were selected for subsequent studies as these conditions supported stable long-term maintenance of differentiated hESC-RPE cultures.

For all downstream experiments, including RNA sequencing, Seahorse metabolic analysis, oxidative stress studies, quantitative PCR, immunofluorescence, and flow cytometric assays, purified day-30 hESC-RPE cells were replated onto either tissue culture-treated plates or Transwell inserts as required and maintained for an additional four weeks in substrate-specific media containing 10 mM glucose (G-RPE), 10 mM sodium pyruvate (P-RPE), or 20 mM sodium L-lactate (L-RPE). Medium was renewed every 3 days according to the standard RPE culture protocol.

Selection of pyruvate and lactate was based on the established role of these metabolites in native RPE metabolism, where lactate generated by photoreceptors is utilised by the RPE following conversion to pyruvate for oxidative energy production. Final substrate concentrations were determined empirically through optimisation studies evaluating long-term maintenance of differentiated RPE cultures.

### 3. Transepithelial electrical resistance (TEER)

Transepithelial electrical resistance (TEER) was measured to assess barrier function and epithelial maturation of hESC-RPE monolayers. Cells were cultured on Synthemax II-coated 0.4 μm Transwell inserts and TEER measurements were obtained at weekly intervals using an EVOM epithelial Voltohmmeter (World Precision Instruments, Sarasota, FL, USA) according to the manufacturer’s instructions. Briefly, electrodes were sterilised in 70% ethanol, equilibrated in culture medium, and positioned in the apical and basal compartments of the Transwell. Resistance values from cell-free inserts were subtracted as background controls, and values were normalised to membrane surface area and expressed as Ω·cm².

### 4. Photoreceptor outer segment phagocytosis assay

Photoreceptor outer segments (POS) were isolated from freshly obtained porcine eyes using sucrose density-gradient centrifugation. Purified POS were labelled with fluorescein isothiocyanate (FITC; Thermo Fisher Scientific) in 0.1 M sodium bicarbonate buffer (pH 9.0) for 1 h at room temperature, washed three times with phosphate-buffered saline (PBS), and resuspended in culture medium. RPE monolayers cultured on Transwell inserts for 8 weeks, were challenged with FITC-labelled POS at a ratio of 10 POS per cell for 2 h at 37°C. Control cultures received unlabelled POS. Following incubation, cells were washed three times with warm PBS to remove unbound POS, dissociated into single-cell suspensions, and analysed using a BD LSR II flow cytometer (BD Biosciences). Phagocytic activity was quantified as the percentage of FITC-positive cells.

### 5. VEGF and PEDF secretion

To assess trophic factor secretion, hESC-RPE cells were cultured on Synthemax II-coated polyester Transwell inserts (0.4 μm pore size; Corning) for approximately 8 weeks to establish mature, polarised monolayers. Twenty-four hours following media replacement, conditioned media were collected separately from the apical and basal chambers. Concentrations of vascular endothelial growth factor (VEGF) and pigment epithelium-derived factor (PEDF) were quantified using commercially available ELISA kits according to the manufacturer’s instructions. Cytokine concentrations were calculated from standard curves and expressed as pg/mL.

### 6. Immunofluorescence staining

RPE monolayers were washed with phosphate-buffered saline (PBS), fixed in 4% paraformaldehyde for 15 min at room temperature, permeabilised with 0.2% Triton X-100 for 20 min, and blocked with 5% bovine serum albumin (BSA) for 1 h. Cells were incubated overnight at 4°C with primary antibodies against ZO-1 (1:125, Invitrogen, 61-7300), RPE65 (1:125, Abcam, ab13826), OTX2 (1:200, Abcam, ab92326), and Ezrin (1:125, Abcam, ab4069). Following three washes with PBS, samples were incubated with Alexa Fluor 488– or Alexa Fluor 568-conjugated secondary antibodies (1:1000; Thermo Fisher Scientific) for 1 h at room temperature. Nuclei were counterstained with Hoechst dye. Images were acquired using an Opera Phenix High-Content Screening System (PerkinElmer, Waltham, MA, USA) and analysed using Harmony software (PerkinElmer). Mean fluorescence intensity was quantified from individual fields and normalised to cell number.

### 7. Seahorse extracellular flux analysis

Cellular bioenergetics were assessed using a Seahorse XFe96 Extracellular Flux Analyzer (Agilent Technologies, Santa Clara, CA, USA). Seahorse sensor cartridges were hydrated overnight in XF calibrant according to the manufacturer’s instructions. For all assays, RPE cells were seeded into Seahorse XF96 cell culture microplates at 40,000 cells/cm² and cultured for 72 h prior to analysis. On the day of the assay, Seahorse XF DMEM assay medium was prepared according to the manufacturer’s recommendations. For mitochondrial stress tests, assay medium was supplemented with 10 mM glucose, 1 mM sodium pyruvate, 2 mM L-glutamine and 5 mM HEPES. For glycolytic stress tests, assay medium was supplemented with 1 mM L-glutamine. Cells were washed twice and incubated in assay medium (180 μL/well) for 45 min at 37°C in a non-CO₂ incubator before measurements were acquired.

For oxidative stress studies, RPE cultures were exposed to 50 μg/mL oxidised low-density lipoprotein (oxLDL) for 24 h prior to Seahorse analysis. Following treatment, culture medium was replaced with Seahorse assay medium immediately before measurements.

Mitochondrial respiration was assessed using the Seahorse XF Cell Mito Stress Test following sequential injection of oligomycin (2 μM), carbonyl cyanide 4-(trifluoromethoxy) phenylhydrazone (FCCP; 1.5 μM), and rotenone/antimycin A (0.5 μM each). Basal respiration, ATP-linked respiration, maximal respiration, and spare respiratory capacity were calculated using Seahorse Wave software. Glycolytic function was evaluated using the Seahorse XF Glycolysis Stress Test following sequential injection of glucose (100 mM), oligomycin (10 μM), and 2-deoxy-D-glucose (2-DG; 500 mM). Glycolysis, glycolytic capacity, and glycolytic reserve were calculated according to the manufacturer’s recommendations.

Following assay completion, cells were stained with Hoechst 33342 (1:1000 dilution) and nuclei were quantified using an Opera Phenix high-content imaging system (PerkinElmer) for cell-number normalisation. OCR and ECAR values were normalised to cell number and expressed as pmol/min/40,000 cells and mpH/min/40,000 cells, respectively.

### 8. Substrate oxidation assay

Substrate utilisation was assessed using the Seahorse XF Substrate Oxidation Stress Test (Agilent Technologies). The assay combines inhibition of mitochondrial substrate utilisation pathways with the Seahorse XF Cell Mito Stress Test to evaluate cellular reliance on oxidative fuel sources. After establishing basal respiration, cells were treated with UK5099 (2 μM), an inhibitor of the mitochondrial pyruvate carrier (MPC), followed by sequential injections of oligomycin, FCCP and rotenone/antimycin A according to the manufacturer’s protocol.

UK5099 inhibits mitochondrial pyruvate transport, thereby limiting oxidation of pyruvate generated either directly from exogenous pyruvate or through upstream metabolism of glucose and lactate. Changes in maximal respiration following UK5099 treatment were used to assess the contribution of pyruvate-dependent mitochondrial metabolism under conditions of increased energetic demand. Maximal respiration was determined following FCCP-induced mitochondrial uncoupling, and substrate dependency was expressed as the percentage reduction in maximal respiration relative to vehicle-treated controls.

### 9. Oxidised low-density lipoprotein treatment

To induce oxidative stress and model AMD-associated mitochondrial dysfunction, hESC-RPE cultures were exposed to oxidised low-density lipoprotein (oxLDL; 50 μg/mL; catalogue number SPA527Hu01) in serum-free DMEM/F12 for 24 h prior to analysis. Untreated cultures maintained in substrate-matched conditions served as controls. Following treatment, cells were subjected to bioenergetic, mitochondrial, flow cytometric, and transcriptomic analyses. In experiments assessing cellular resilience to severe oxidative stress, cultures were challenged with a higher oxLDL concentration (75 μg/mL) for 24 h.

### 10. Mitochondrial membrane potential

Mitochondrial membrane potential was assessed using tetramethylrhodamine ethyl ester perchlorate (TMRE; Invitrogen, T669). Following treatment, cells were incubated with TMRE according to the manufacturer’s instructions, harvested by trypsinisation, and analysed by flow cytometry. Dead cells were excluded by viability staining and forward- and side-scatter gating. TMRE fluorescence intensity was quantified using FlowJo software (BD Biosciences) and expressed relative to untreated controls. Reduced TMRE fluorescence was interpreted as loss of mitochondrial membrane potential.

### 11. Cellular and mitochondrial reactive oxygen species

Intracellular and mitochondrial reactive oxygen species (ROS) were quantified by flow cytometry. hESC-RPE cells were seeded at 100,000 cells/cm² on Synthemax-coated 96-well plates and cultured for 4 weeks prior to analysis. For cellular ROS measurements, cells were incubated with 10 μM CM-H2DCFDA (Thermo Fisher Scientific, C6827) for 30 min at 37°C. For mitochondrial ROS measurements, cells were incubated with 5 μM MitoSOX Red (Thermo Fisher Scientific, M36008) for 10 min at 37°C. Cells were subsequently washed three times with PBS and exposed to oxLDL (50 μg/mL) in serum-free DMEM/F12 for 24 h. Following treatment, cells were harvested by trypsinisation and stained with either 7-aminoactinomycin D (7-AAD; Thermo Fisher Scientific, A1310) for cellular ROS analysis or DAPI for mitochondrial ROS analysis to exclude non-viable cells. Forward– and side-scatter parameters were used to exclude debris and cellular aggregates. Cellular ROS was quantified as the mean fluorescence intensity (MFI) of DCF-DA fluorescence (Ex/Em: 488/530 nm), while mitochondrial ROS was quantified as the MFI of MitoSOX fluorescence (Ex/Em: 510/580 nm) using a FACS Celesta Cell Analyzer (BD Biosciences). A minimum of 10,000 events were acquired per sample and data were analysed using FlowJo software.

### 12. Mitophagy assay

Mitophagy was assessed using the Mitophagy Detection Kit (MD01; Dojindo Molecular Technologies) according to the manufacturer’s instructions. Following experimental treatments, cells were stained with the mitophagy detection reagent, harvested, and analysed by flow cytometry. Fluorescence intensity was quantified using FlowJo software and expressed relative to untreated controls as an index of mitophagic activity.

### 13. RNA sequencing

Total RNA was isolated from metabolically conditioned hESC-RPE cultures using the RNeasy Mini Kit (Qiagen). RNA sequencing libraries were prepared by Singleron Biotechnologies using the AccuraCode® RNA-seq platform and sequenced on an Illumina NovaSeq 6000 instrument using paired-end 150 bp reads.

### 14. RNA-sequencing data processing and differential expression analysis

Raw sequencing data were processed using the CeleScope bulk RNA workflow. Reads were aligned using STAR and quantified using featureCounts to generate gene-level expression matrices. Differential gene expression analysis was performed using DESeq2, with statistical significance determined using Benjamini-Hochberg false-discovery rate correction. Genes with an adjusted P value < 0.05 were considered significantly differentially expressed. For biological interpretation, genes with an absolute log₂ fold change ≥1 were considered strongly regulated. Sample reproducibility was confirmed by principal component analysis and pairwise Pearson correlation **[Figure 7S(ii)].**

Differential gene expression (DEG) analyses and functional gene set comparisons across experimental groups were provided by Singleron as a pre-computed data package. For module analysis, curated gene sets were obtained via targeted text-mining and data curation within the SciSpace platform, using KEGG pathway annotations, Gene Ontology terms, and related pathway resources to extract discrete subsets of genes mapping to key metabolic pathways, including mitochondrial respiration and glycolysis. These curated metabolic gene lists were subsequently exported and provided to a biostatistician for final downstream statistical verification, network modeling, and pathway analysis.

### 15. Gene set curation and single-sample gene set enrichment analysis (ssGSEA)

To assess coordinated transcriptional programmes associated with metabolic conditioning, gene sets were curated *a priori* and independently of the differential gene expression results to avoid circularity in module construction. Gene modules were assembled from a combination of KEGG pathway annotations, Gene Ontology Biological Process terms **[Figure 6S(iii)]**, published literature describing retinal pigment epithelium metabolism and function, and manual expert curation of pathway-specific functional subgroups.

Ten biologically relevant modules were generated encompassing RPE identity, mitochondrial respiration, glycolysis and pyruvate metabolism, ribosome biogenesis and translation, extracellular matrix deposition, extracellular matrix remodelling, redox stress and antioxidant responses, fatty acid metabolism, mitophagy and autophagy, and tricarboxylic acid (TCA) cycle and anaplerotic metabolism. The complete gene composition of each module is provided in **Table 1**.

**Table 1.** Functional gene modules used for single-sample gene set enrichment analysis (ssGSEA).

| **Module** | **Functional scope** | **Genes (n)** | **Key subgroups** |
|---|---|---|---|
| **RPE Identity** | Canonical RPE markers | ~78 | Visual cycle, ion transport, phagocytosis, TFs, tight junctions/polarity |
| **Mitochondrial Respiration (OXPHOS)** | Respiratory chain complexes I–V | ~57 | CI (NDUF), CII (SDH), CIII (UQCR), CIV (COX), CV (ATP5) + TFAM |
| **Glycolysis & Pyruvate Metabolism** | Glycolytic flux and pentose phosphate pathway | ~22 | Glycolysis (SLC2A1→LDHA), PPP (G6PD, PGD, RPIA) |
| **Ribosome Biogenesis & Translation** | Ribosomal proteins and assembly factors | ~46 | 40S (RPS) and 60S (RPL) structural subunits |
| **ECM Deposition** | Structural ECM and pro-fibrotic signalling | ~17 | Collagens, fibronectin, laminin, integrins, TGF-β |
| **ECM Remodelling** | Matrix proteases and inhibitors | ~9 | TIMPs, ADAMTS proteases, matrilins |
| **Redox Stress & Antioxidant Response** | Oxidative stress sensing and neutralisation | ~28 | Thioredoxin/peroxiredoxin system, NRF2 targets (NQO1, HMOX1, GCLC), stress TFs (ATF3, DDIT3) |
| **Fatty Acid Metabolism** | FA uptake, β-oxidation, and transcriptional control | ~21 | FA uptake/transport (FABP3/5, SLC27A4, BDH1), β-oxidation enzymes (HADHA/B, ACADVL, ACADM), master regulators (CPT1A, PPARA, PPARGC1A/B) |
| **Mitophagy & Autophagy** | Mitochondrial quality control and dynamics | ~31 | Fission (DNM1L/DRP1, FIS1, MFF), fusion (MFN1/2, OPA1), mitophagy initiation (PINK1, PRKN), receptors (BNIP3, BNIP3L, FUNDC1), cargo adaptors (SQSTM1, OPTN), TOM-TIM import complex |
| **TCA Cycle & Anaplerotic Metabolism** | Central carbon entry and replenishment | ~31 | PDH complex (PDHA1, PDHB, DLAT, DLD, PDHX), TCA enzymes (CS→MDH2), anaplerotic entry (PC, ME1/2, GLS/GLUD1, GOT1/2, SLC1A5, PCCA/B) |

Single-sample gene set enrichment analysis (ssGSEA) was performed using the GSVA package in R. Module enrichment scores were calculated from variance-stabilized normalized expression matrices and used to compare pathway activity across substrate-conditioned and oxLDL-treated hESC-RPE cultures.

### 16. Quantitative real-time PCR

Total RNA was isolated from hESC-RPE cultures using the RNeasy Mini Kit (Qiagen) according to the manufacturer’s instructions. Complementary DNA (cDNA) was synthesised from 1 μg of total RNA using the iScript cDNA Synthesis Kit (Bio-Rad). Quantitative real-time PCR (qRT-PCR) was performed in technical triplicates using KAPA SYBR FAST Master Mix on a Quant Studio 3 Real-Time PCR System (Applied Biosystems). Gene-specific primers were designed to generate amplicons of 75-200 bp. Target genes were selected to validate RNA sequencing findings and included oxidative stress response (NFE2L2), mitochondrial biogenesis (TFAM), energy sensing (PRKAB1), fatty acid metabolism (ACACA), and glucose transport (SLC2A1/GLUT1). Gene expression levels were normalised to glyceraldehyde-3-phosphate dehydrogenase (GAPDH), and relative transcript abundance was calculated using the 2^-ΔΔCt method. Primer sequences are provided in **Table 2**.

**Table 2.**
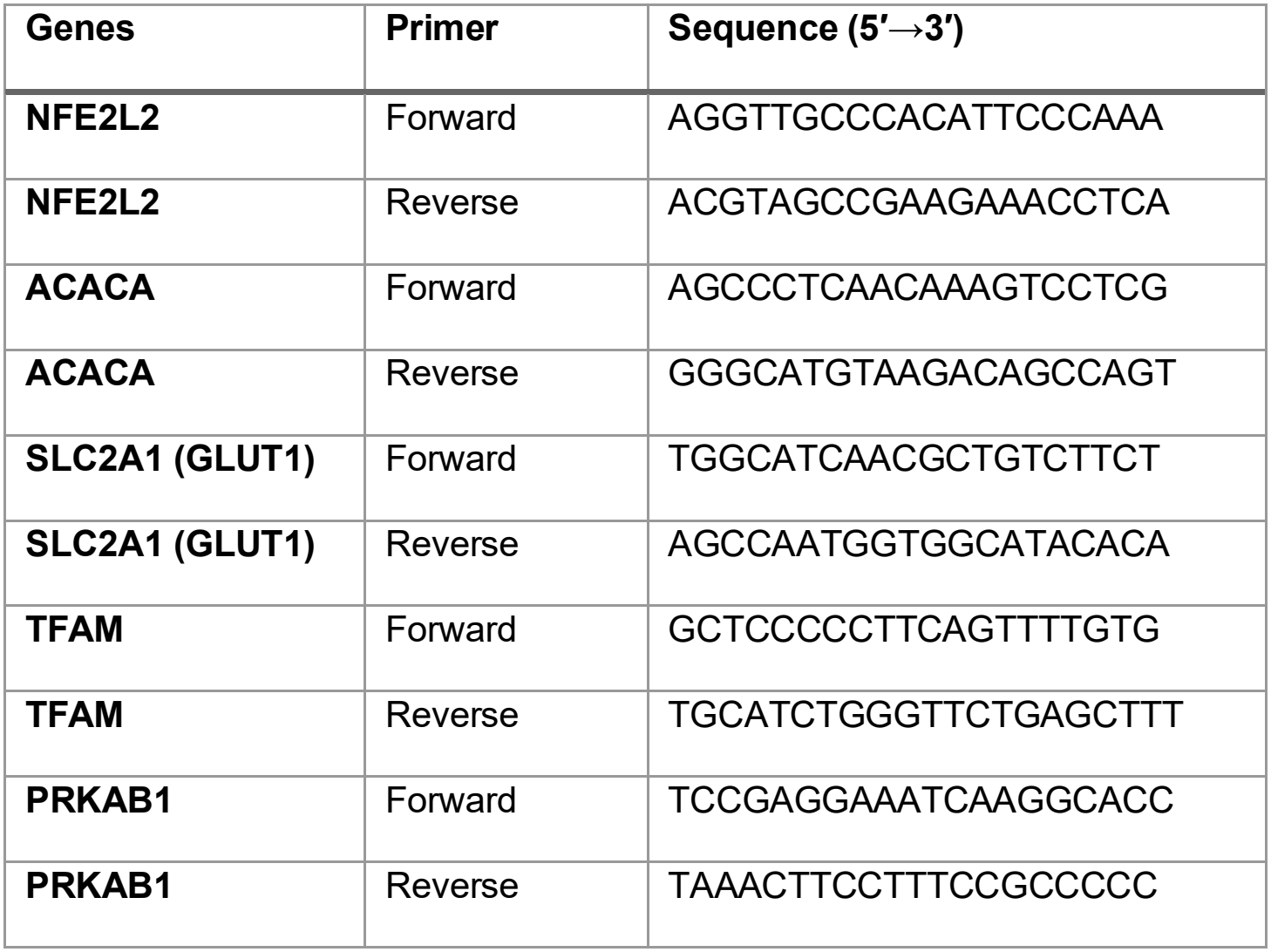
Primer sequences used for quantitative real-time PCR validation.

### 17. Comparison with healthy donor RPE transcriptomic datasets

To evaluate whether metabolic conditioning improves the physiological relevance of hESC-RPE cultures, transcriptomic profiles were compared with publicly available human RPE datasets generated by Voigt et al. (GEO accession: GSE135922)^55^ and Orozco et al. (Zenodo accession: 10.5281/zenodo.7532115; Single Cell Portal accession: SCP2012)^56^. RPE populations were identified based on expression of canonical RPE markers, including RPE65, BEST1, and OTX2, and extracted for downstream analysis. Donor-specific RPE expression profiles were generated from healthy human donor samples and compared with substrate-conditioned hESC-RPE transcriptomes. Normalized expression matrices were matched using shared gene identifiers, and Pearson correlation coefficients were calculated to assess transcriptomic similarity between hESC-RPE cultures and native human RPE. Correlation matrices were generated and visualized in R.

### 18. Statistical analysis

Data are presented as mean ± standard deviation (SD). Statistical analyses were performed using GraphPad Prism version 11.1.0 (GraphPad Software, San Diego, CA, USA). Comparisons between two groups were conducted using an unpaired two-tailed Student’s *t*-test. Comparisons among three or more groups were performed using one-way analysis of variance (ANOVA) followed by Tukey’s multiple-comparisons post hoc test. For RNA-sequencing analyses, differential gene expression was assessed using DESeq2 with Benjamini-Hochberg correction for multiple testing, and genes with a false discovery rate (FDR)-adjusted *P* value < 0.05 were considered significantly differentially expressed. Unless otherwise specified, a two-sided *P* value < 0.05 was considered statistically significant.

## Authorship contribution statement

**Mayuri Bhargava:** Writing – original draft, conceptualization, review & editing, Supervision, Funding acquisition. **Asfa Alli-Shaik:** Writing – review and editing, RNA seq data analysis and data generation. **Yeo Yan Zhuang, Vinod Selvan, Karishma Mehta** – review and generation of data. **Regha Kakkad, and Xinyi Su**: review & editing, Supervision.

## Acknowledgments

We thank Dr Bhav Harshad Parikh for his helpful discussions and support during this work. During the preparation of this work, the author(s) used Muse (Meta AI) and Microsoft Co-pilot for language editing and grammatical refinement of the manuscript text, and SciSpace for curation of gene sets from KEGG and Gene Ontology resources as described in the Methods. After using these tools, the author(s) reviewed and edited the content as needed and take(s) full responsibility for the content of the published article.

## Data sharing statement

The raw data supporting the findings of this study will be made available in Mendeley Data at https://doi.org/10.17632/tssfw6387m.1 (CC BY 4.0). The deposit contains the raw data underlying all figures and the processed RNA sequencing data. It is embargoed until 2 March 2027 and will be openly available after that date, with no access restrictions. The donor RPE transcriptomic datasets analysed in Figure 6 are publicly available from GEO (accession GSE135922) and Zenodo (DOI: 10.5281/zenodo.7532115; Single Cell Portal SCP2012). Supplementary information will be available with the article

## Supplementary Figures

Oxidative substrate conditioning promotes metabolic flexibility and mitochondrial resilience in human stem cell-derived RPE

Mayuri Bhargava et al.

**Figure 2S(i).**
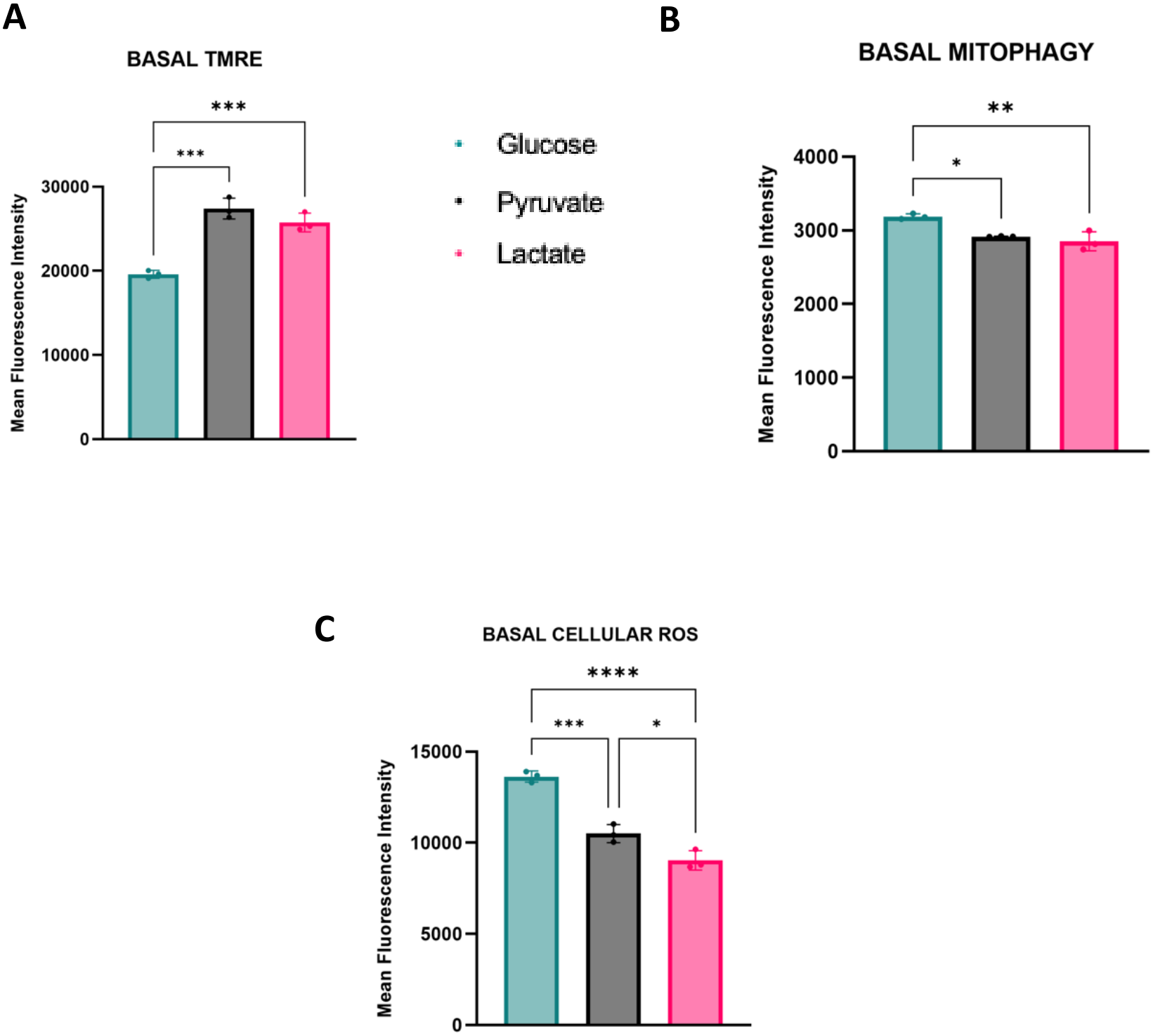
| Oxidative substrate conditioning alters mitochondrial homeostasis and redox status under basal conditions. **(A)** Mitochondrial membrane potential assessed by TMRE fluorescence in RPE cultured under glucose (10 mM), pyruvate (10 mM), or lactate (20 mM) conditions. **(B)** Basal mitophagy measured using a mitophagy reporter assay in substrate-conditioned RPE. **(C)** Basal cellular reactive oxygen species (ROS) quantified using a fluorescent ROS probe in RPE cultured under glucose, pyruvate, or lactate conditions. Data are presented as mean ± SD. Statistical analyses were performed using one-way ANOVA followed by Tukey’s multiple-comparisons test. *\*P* < 0.05, **P < 0.01, *\*\*\*P* < 0.001, ****P < 0.0001.

**Figure 4S(i).**
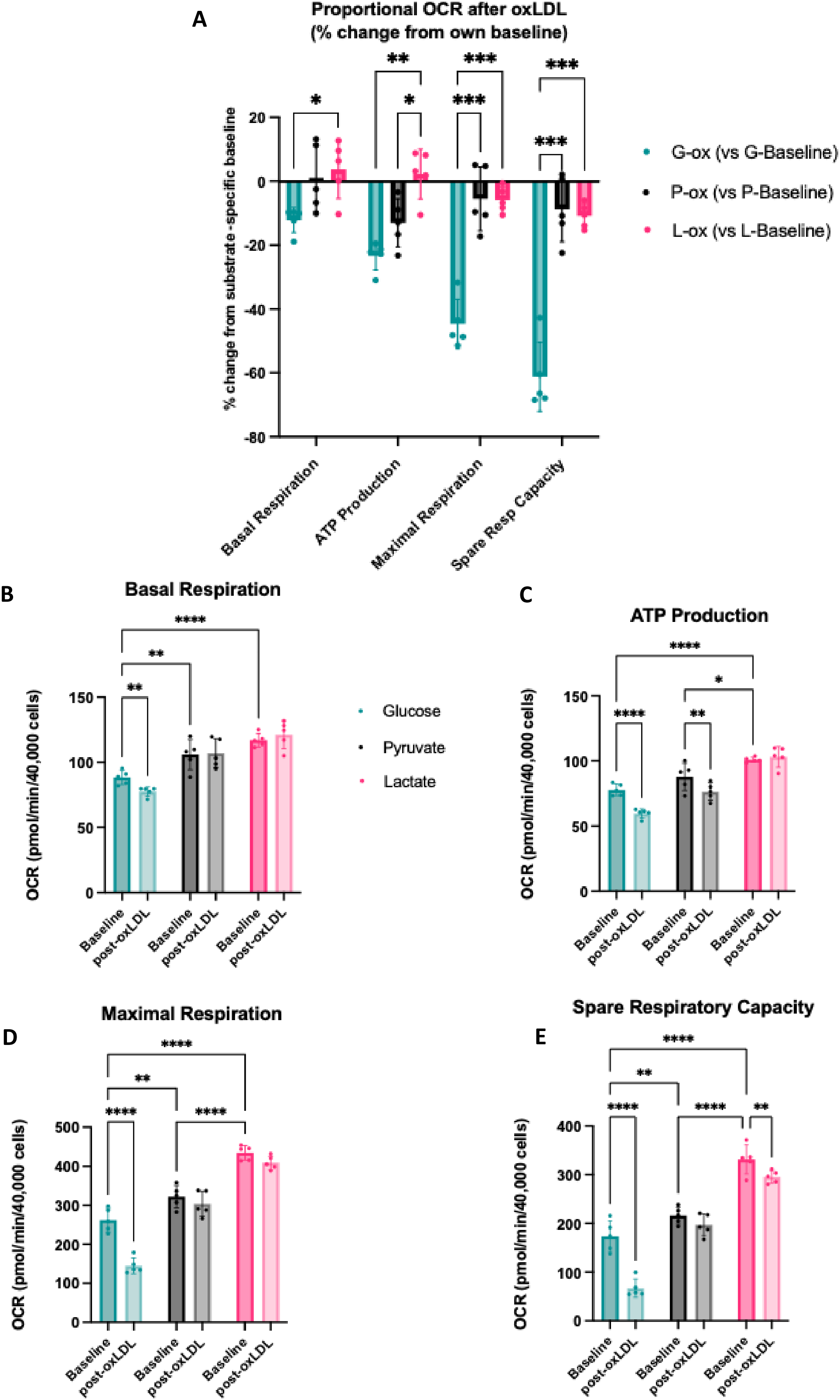
| Oxidative substrate-conditioned RPE exhibit enhanced preservation of mitochondrial respiratory function following oxLDL challenge. **(A)** Proportional change in basal respiration, ATP production, maximal respiration, and spare respiratory capacity following oxLDL exposure, expressed as percentage change relative to the corresponding substrate-specific baseline condition. Percentage change was calculated as: [(post-oxLDL value − mean of substrate-matched baseline group) / mean of substrate-matched baseline group] × 100. Baseline and oxLDL-treated conditions were measured in independent wells; therefore, values were normalised to the substrate-matched group mean rather than calculated from paired measurements. **(B–E)** Absolute OCR values for basal respiration (**B**), ATP production (**C**), maximal respiration (**D**), and spare respiratory capacity (**E**) under basal conditions and following oxLDL treatment. Data are presented as mean ± SD. Statistical analyses were performed using two-way ANOVA followed by Tukey’s multiple-comparisons test. *\*P* < 0.05, **P < 0.01, *\*\*\*P* < 0.001, ****P < 0.0001.

**Figure 4S(ii).**
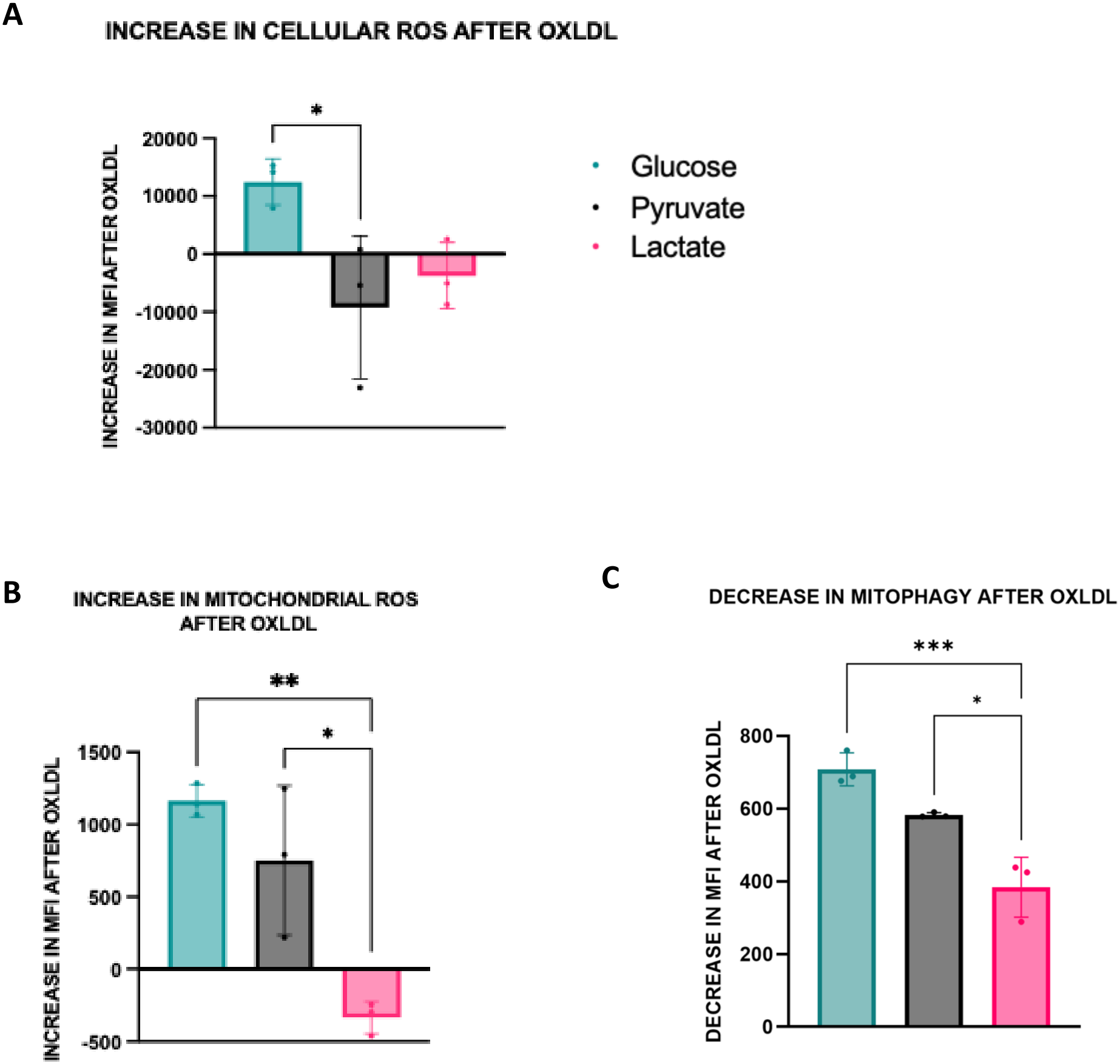
| Glucose-free substrate conditioning attenuates oxLDL-induced oxidative stress and preserves mitophagy flux. **(A)** Increase in total cellular ROS (median fluorescence intensity, MFI) following oxLDL treatment. Glucose-conditioned RPE show markedly greater ROS accumulation (∼10-fold higher) compared with pyruvate– and lactate-conditioned cells, indicating enhanced antioxidant capacity under glucose-free conditions. **(B)** Increase in mitochondrial ROS (MFI) following oxLDL treatment. Mitochondrial superoxide generation after oxLDL exposure is significantly greater in glucose-conditioned RPE compared with lactate-conditioned cells, with pyruvate showing an intermediate response. **(C)** Decrease in mitophagy flux (MFI) following oxLDL treatment. Glucose-conditioned RPE exhibit the greatest suppression of mitophagic activity, while lactate-conditioned RPE show significantly preserved mitophagy after oxLDL stress. Pyruvate-conditioned cells exhibit an intermediate phenotype. Data are presented as mean ± SD with individual biological replicates overlaid. Statistical significance was determined by one-way ANOVA with Tukey’s multiple-comparison test. *p < 0.05, **p < 0.01, ***p < 0.001.

**Figure 4S(iii).**
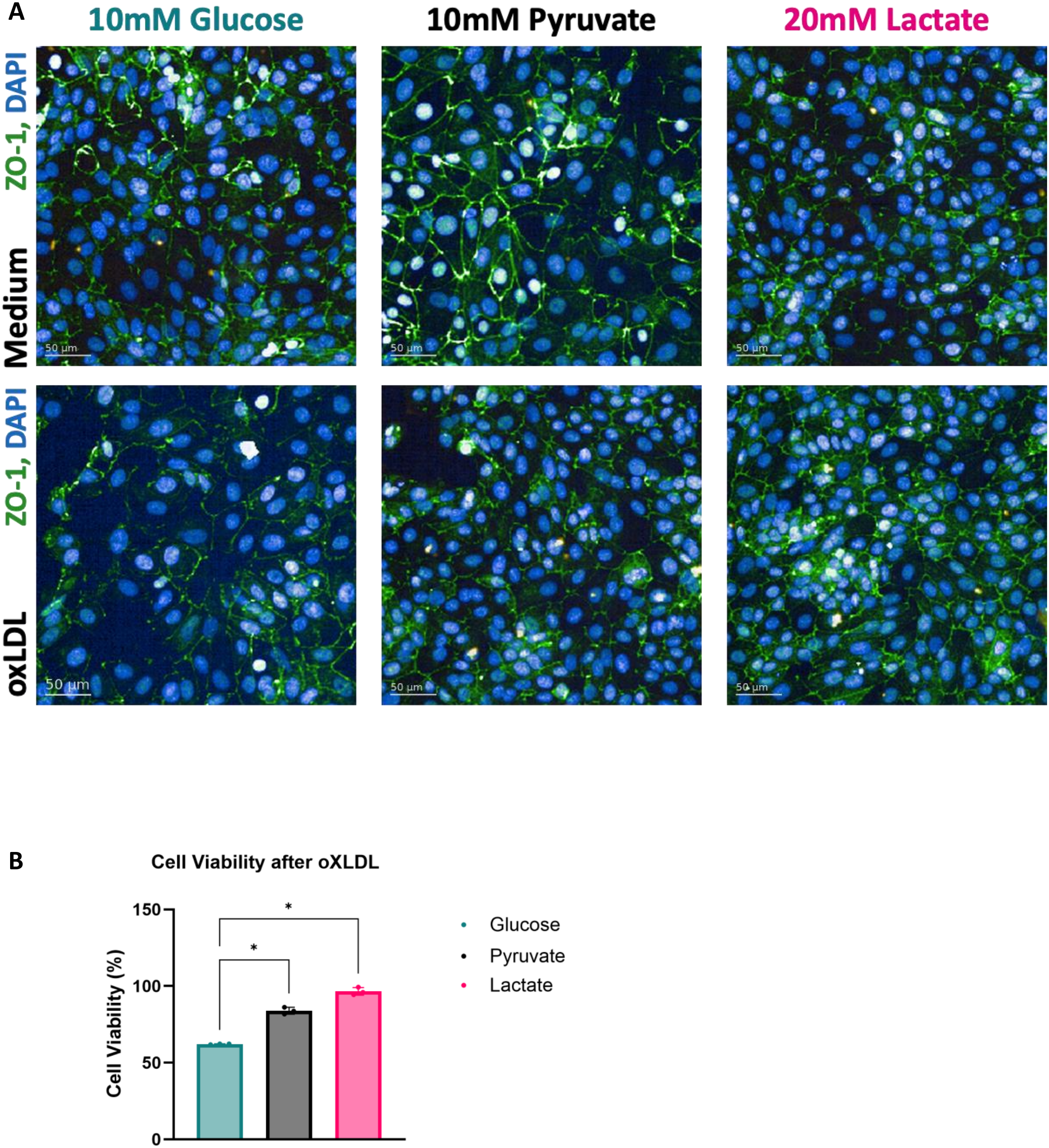
| Glucose-free substrate conditioning improves resistance to oxLDL-induced RPE injury. **(A)** Representative immunofluorescence images of hESC-RPE cultured in glucose (10 mM), pyruvate (10 mM), or lactate (20 mM) and stained for ZO-1 (green) and DAPI (blue) under basal conditions (Medium) and following 75 µg oxLDL exposure. Scale bar = 50 µm. **(B)** Cell viability following exposure to oxLDL. Data are presented as mean ± SD with individual biological replicates overlaid. Statistical significance was determined by one-way ANOVA with Tukey’s multiple-comparison test. *p* < 0.05.

**Figure 6S(i).**
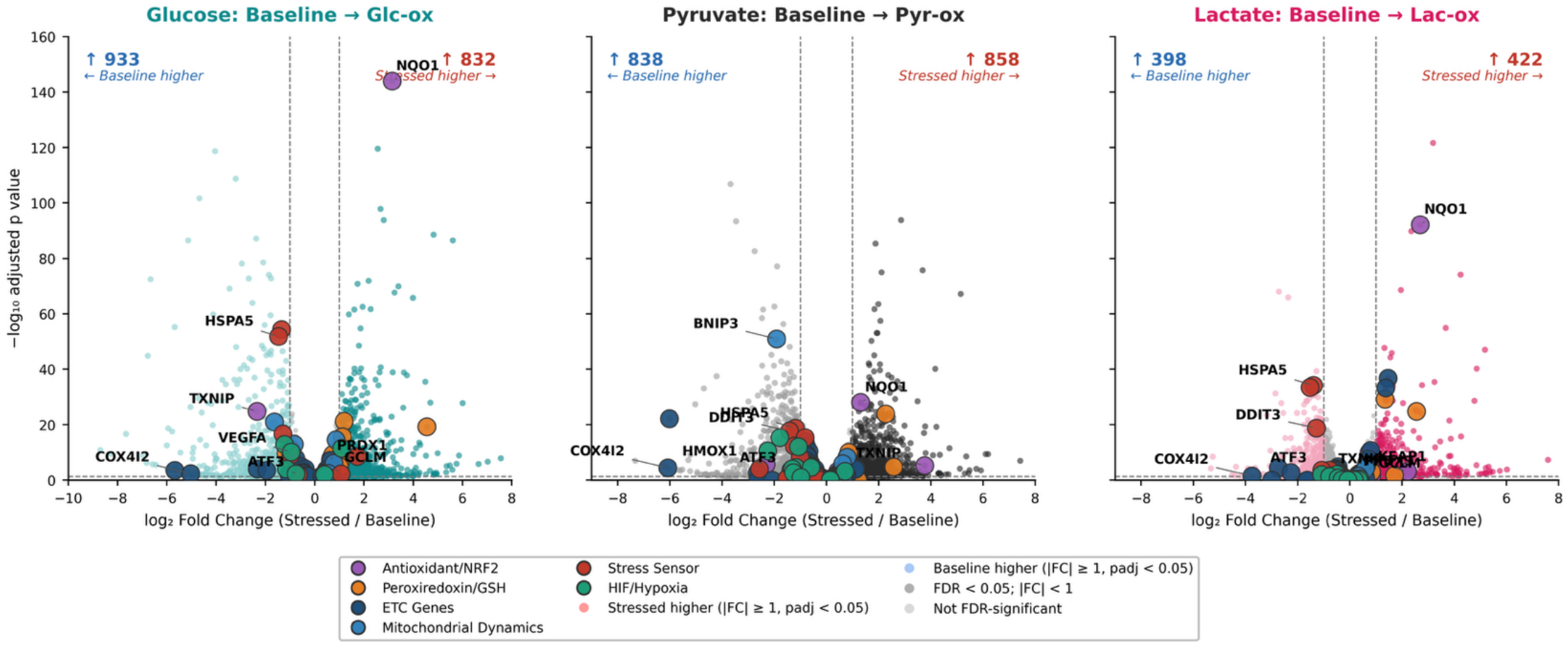
| Transcriptome-wide responses to oxLDL stress across substrate conditions. **(A–C)** Volcano plots showing differential gene expression between RPE exposed to oxLDL and substrate-matched baseline controls in glucose-conditioned (**A**; G-ox vs G), pyruvate-conditioned (**B**; P-ox vs P), and lactate-conditioned (**C**; L-ox vs L) RPE. Genes enriched following oxLDL exposure are shown on the right, whereas genes enriched under basal conditions are shown on the left. Selected differentially expressed genes are annotated. Horizontal dashed lines indicate the FDR-adjusted significance threshold (q < 0.05). Vertical dashed lines indicate |log₂ fold-change| = 1.

**Figure 6S(ii).**
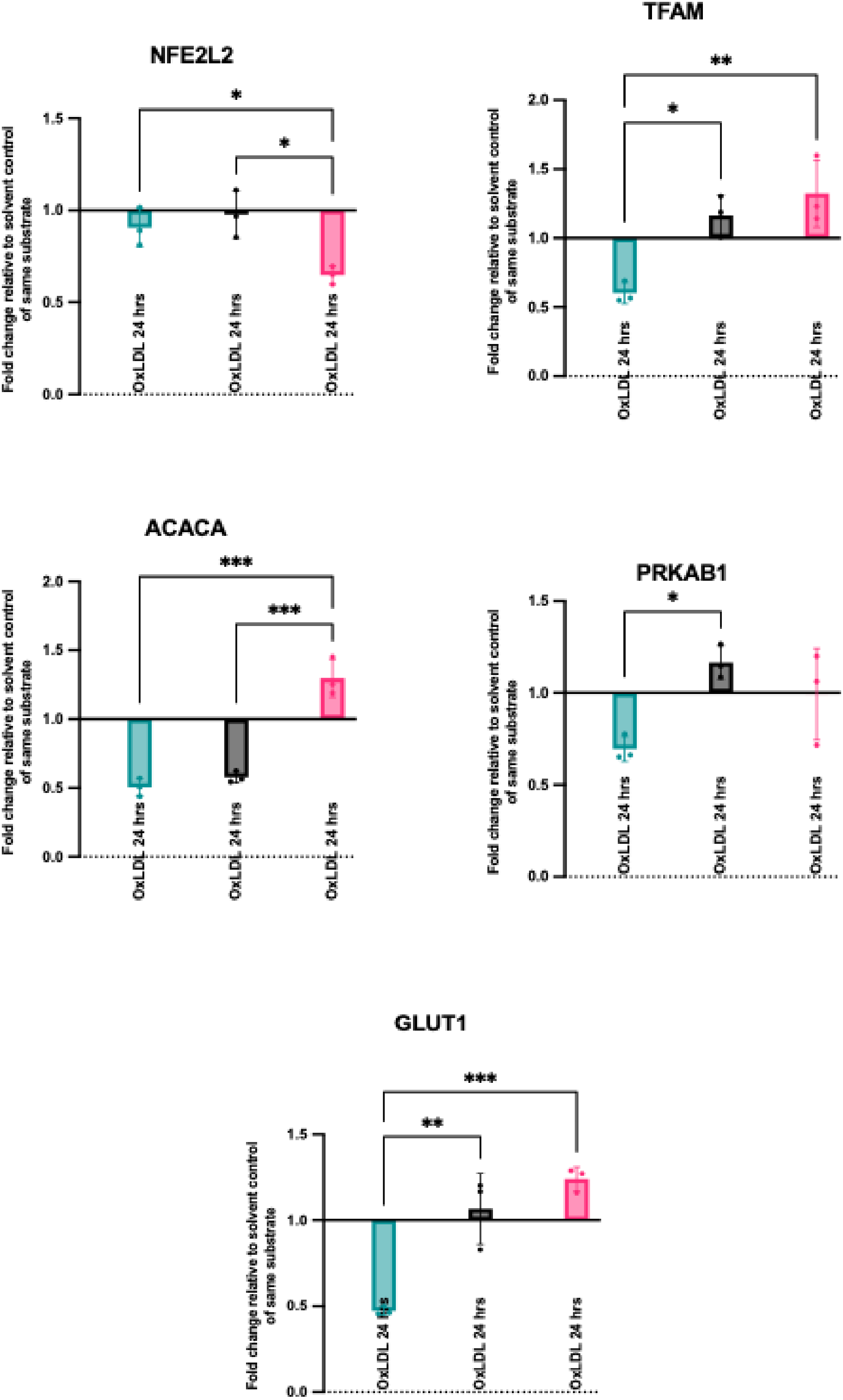
| qRT-PCR validation of substrate-dependent transcriptional responses following oxLDL challenge. Quantitative RT-PCR analysis of **NFE2L2, GLUT1, ACACA, PRKAB1,** and **TFAM** in glucose-conditioned (G-RPE), pyruvate-conditioned (P-RPE), and lactate-conditioned (L-RPE) cells 24 h following oxLDL treatment. Gene expression is presented as fold change relative to the corresponding substrate-matched vehicle control (horizontal line = 1.0). Values greater than 1 indicate increased expression following oxLDL treatment, whereas values less than 1 indicate reduced expression relative to baseline. Data are presented as mean ± SD. Statistical analyses were performed using one-way ANOVA followed by Tukey’s multiple-comparisons test. *\*P* < 0.05, **P < 0.01, *\*\*\*P* < 0.001.

**Figure 6S(iii).**
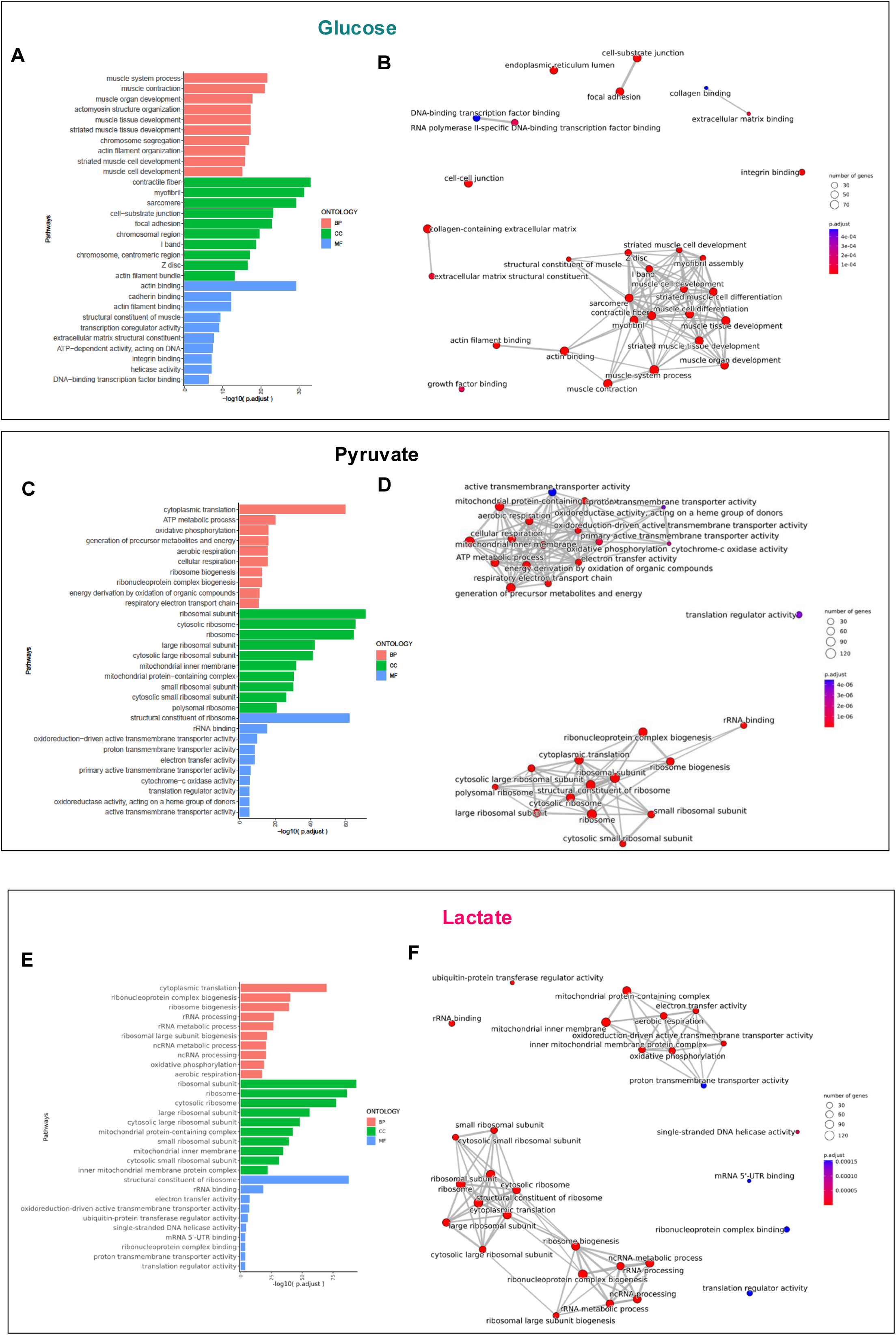
| Substrate-dependent baseline pathway enrichment in hESC-derived RPE. **(A)** Gene Ontology (GO) enrichment analysis of genes upregulated at baseline in glucose-conditioned RPE. **(B)** GO term network map of genes upregulated at baseline in glucose-conditioned RPE. Node size represents the number of genes assigned to each GO term and colour intensity indicates statistical significance. **(C)** Gene Ontology (GO) enrichment analysis of genes upregulated at baseline in pyruvate-conditioned RPE. **(D)** GO term network map of genes upregulated at baseline in pyruvate-conditioned RPE. Node size represents the number of genes assigned to each GO term and colour intensity indicates statistical significance. **(E)** Gene Ontology (GO) enrichment analysis of genes upregulated at baseline in lactate-conditioned RPE. **(F)** GO term network map of genes upregulated at baseline in lactate-conditioned RPE. Node size represents the number of genes assigned to each GO term and colour intensity indicates statistical significance. Bars represent −log₁₀(adjusted *P* value). GO terms are grouped according to Biological Process (BP), Cellular Component (CC), and Molecular Function (MF).

**Figure 7S(i).**
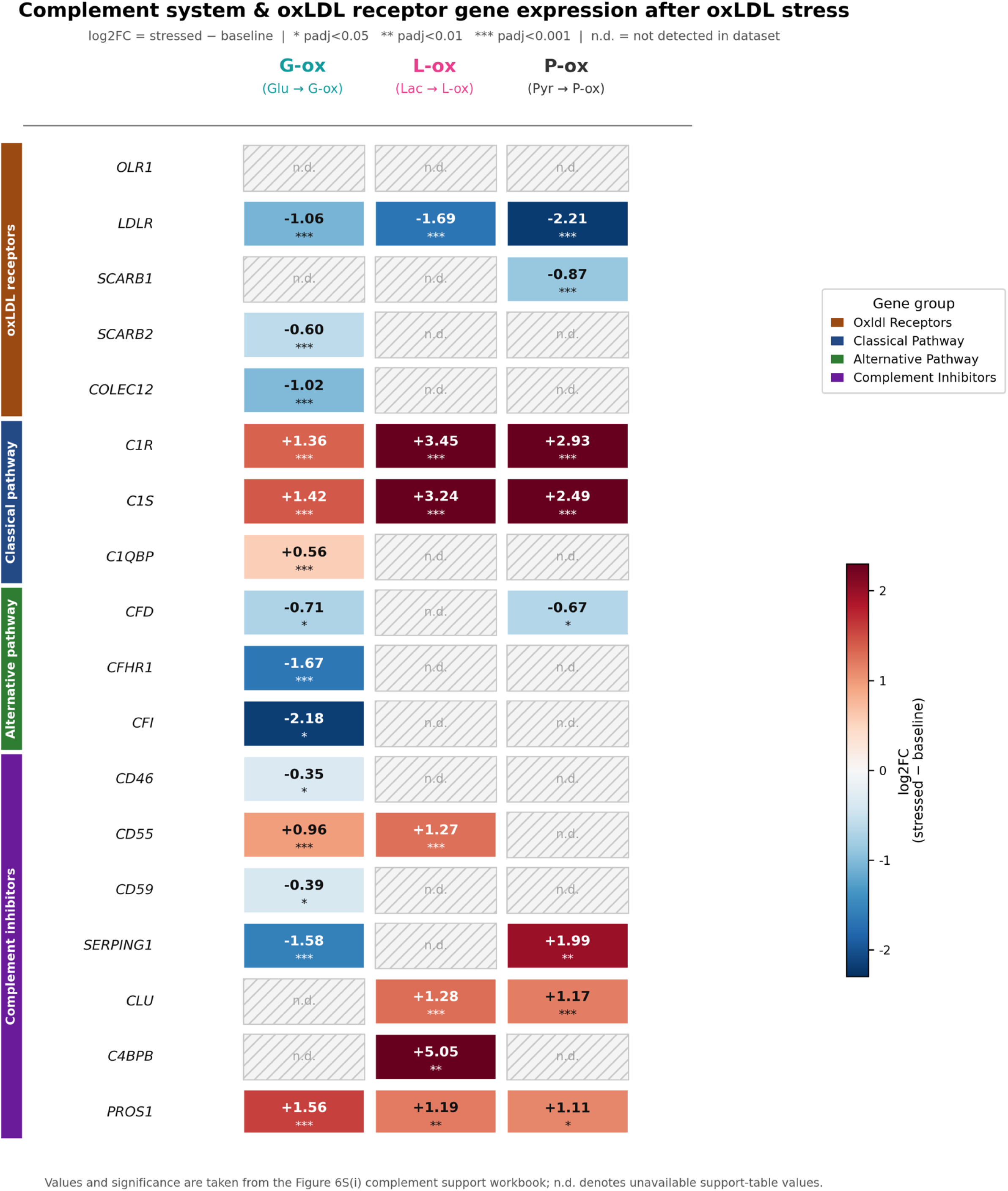
| Expression of complement pathway and oxidised LDL receptor-associated genes across substrate conditions. Heatmap showing expression of complement pathway and oxLDL receptor-associated genes across glucose (G), pyruvate (P), and lactate (L) conditions under basal and oxLDL-treated states (G-ox, L-ox, P-ox). Gene categories include oxLDL receptors (**LDLR, SCARB1, SCARB2, COLEC12, OLR1**), classical complement pathway genes (**C1R, C1S,** and **C1QBP**), alternative complement pathway genes (**CFD, CFHR1,** and **CFI**), and complement regulatory genes (**CD46, CD55, CD59, SERPING1, CLU, C4BPB,** and **PROS1**). Colour scale represents log₂ fold-change (stressed minus baseline).

**Figure 7S(ii).**
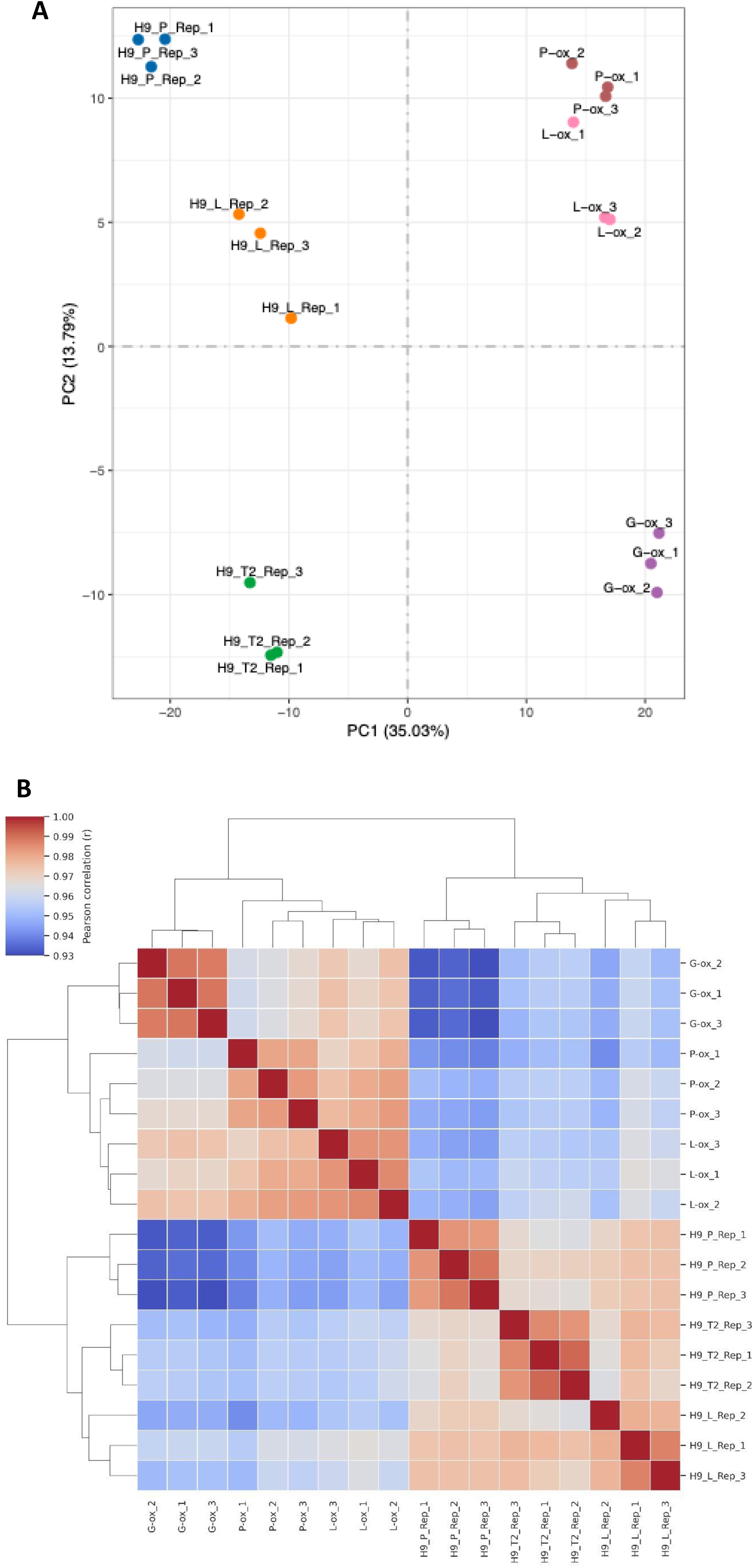
| RNA-seq quality control and sample clustering. **(A)** Principal component analysis (PCA) of RNA-seq samples from glucose (G), pyruvate (P), and lactate (L) conditions under basal and oxLDL-treated states (G-ox, P-ox, and L-ox). **(B)** Sample-to-sample Pearson correlation heatmap generated from normalised RNA-seq expression values across all samples. Colour scale represents Pearson correlation coefficients.

